# Ambient plasma cell transcripts as the source of immunoglobulin in cancer cells from droplet sequencing

**DOI:** 10.64898/2026.12.07.772109

**Authors:** Thai Huu Loc Tran, Van Thanh Le, Cong Khanh Nguyen, Thi Van Nguyen

**Affiliations:** Department of Obstetrics and Gynecology, Hong Hung Hospital, Tay Ninh City 80116, Viet Nam; HOPE Research Center, My Duc Hospital, Ho Chi Minh City, Viet Nam; Department of Obstetrics and Gynecology, My Duc Phu Nhuan Hospital, Ho Chi Minh City, Viet Nam; University of Medicine and Pharmacy at Ho Chi Minh City, Ho Chi Minh City, Viet Nam; Department of Artificial Intelligence Convergence, Chonnam National University, Gwangju 61186, Republic of Korea

## Abstract

Single-cell RNA sequencing studies linked immunoglobulin (Ig) transcripts in malignant cells to metastasis. Cell suspensions also contain cell-free RNA, and most plasma-cell transcripts come from Ig genes. We tested whether Ig in non-B cells carries the signature of plasma cells in the same sample. In 58 atlases with 16.3 million cells, Ig in five non-B cell classes arrived with plasma-cell marker transcripts at the plasma-cell ratio and rose with plasma-cell Ig load. The epithelial Ig repertoire matched its own sample’s plasma cells in 42.8% of samples, below the prespecified 70%. In lung cancer, malignant and T and natural killer cells were Ig-high at similar rates at matched transcript counts. In 11 droplet runs from two patients, blood T and natural killer cells pooled with tumour cells carried tumour-level Ig. In eight donor-tissue pairs, plate-based libraries, which lyse cells separately, contained 530-fold less epithelial Ig relative to plasma cells than droplet libraries. Carcinoma lines had median Ig RNA four orders of magnitude below myeloma lines, and carcinoma cells grown in mice carried almost no human Ig. Ig transcripts assigned to cancer cells in droplet data largely match ambient plasma-cell RNA, and claims of cancer-cell Ig require controls for this source.

## Introduction

Immunoglobulin (Ig) genes are rearranged and transcribed in B cells. Terminal differentiation into antibody-secreting plasma cells changes the transcriptome of the cell (1,2), and Ig genes contribute about two thirds of the transcripts of human intestinal plasma cells (3). Plasma cells also express genes that act with antibody production or sustain the cell, among them JCHAIN, which encodes the joining chain of secreted IgM and IgA (4), MZB1, which supports antibody secretion in mouse B cells (5), and TNFRSF17, which encodes the survival receptor B-cell maturation antigen (6). In mouse Ig genes, lymphocyte-specific enhancers in the joining-constant (J-C) introns of the heavy-chain (7) and kappa loci (8), and sequences downstream of the kappa transcription start (9), drive transcription of rearranged genes. Several reports have nonetheless described Ig production by epithelial cancer cells. IgG was detected in carcinomas of the breast, colon, liver and lung and in epithelial cancer lines, where its blockade inhibited growth (10), and later work described IgM production, a distinct regulation of Ig transcription and a sialylated cancer IgG that activates c-Met-SOX2 signalling (11–13). Reviews now treat Ig from non-B cells as an established class of Ig with roles in cancer (14,15) and distinct genetic characteristics (16).

Single-cell RNA sequencing (scRNA-seq) has since provided evidence for this concept across the cell types of a tumour. In small cell lung cancer, Ig-secreting malignant lineages were placed at the invasive front of tumours by droplet scRNA-seq and spatial transcriptomics (17). In non-small cell lung cancer, a study of lymph node metastasis reported higher Ig transcripts in the periphery of tumours and increased expression of CD274, which encodes programmed death-ligand 1 (PD-L1), in Ig-high malignant cells (18). IGHG1-positive malignant epithelial cells were proposed as the terminal differentiation state of the epithelium in primary tumours with brain metastasis (19). In pancreatic cancer, cancer-cell-derived sialylated IgG has been put forward as an immunotherapeutic target (20). The lung cancer studies assign Ig transcripts to malignant cells mainly on the basis of single-cell or single-nucleus RNA data and spatial transcriptomics (17–19). One added protein staining and immunoblots of small cell lung cancer lines (17), another knockdown of IGHG4 in lung cancer lines (18), and the third reported clinical and in vitro validation of the MIF-CD74 and APP-CD74 axis (19).

This assignment depends on what is captured with each cell. Droplet methods (21) load a cell suspension, and cell-free RNA released into it by lysed or damaged cells enters the droplets together with the cells (22,23). Microwell methods, one of which was used in the lymph node study (18), also load cells from a suspension. The composition of this ambient RNA differs between experiments (24). In mouse kidney experiments, background molecules, most of them ambient RNA, made up on average 3% to 35% of the transcripts counted per cell or nucleus, with the highest value in a nucleus preparation (25). Methods are available that separate cells from empty droplets (22,26) and that estimate and remove ambient RNA (23,24,26), but their removal of background is partial and varies between methods (25). Plasma cells are a likely source of such contamination, because most of their transcripts come from Ig genes (3) and because they infiltrate many tumours (27). In non-small cell lung cancer, a higher plasma-cell gene signature is associated with longer survival under PD-L1 blockade (28).

The two sources make different predictions that can be tested in public data. Ambient Ig enters every droplet together with the other transcripts of plasma cells, carries the repertoire of the plasma cells of that sample and rises with their number. It should appear equally in cells that cannot make Ig and should vanish when plasma cells are absent. Ig made by the epithelial cell carries no plasma-cell programme, need not match the plasma-cell repertoire of the sample and should persist in cultured cancer cells and in human tumours grown in mice, whose plasma cells make mouse Ig. Its production would also be expected to leave the Ig loci of the tumour cells accessible. Whether droplet Ig in cancer cells follows the first or the second set of predictions has not been determined.

This study aimed to determine whether Ig transcripts assigned to malignant and other non-B cells in droplet single-cell data carry the signature of the plasma cells of the same sample, and whether carcinoma cells produce Ig when this source is removed. Across single-cell atlases, hashtag-pooled runs and plate-based libraries, Ig in non-B cells followed the plasma cells of the same suspension. Carcinoma cells carried little or no Ig RNA in culture and as xenografts, and their heavy-chain Ig locus was closed in colorectal cancer.

## Materials and Methods

### Study design

Each analysis contrasts two sources of Ig transcripts in non-B cells: RNA of the plasma cells of the same suspension and Ig made by the non-B cell itself (Figure 1). The analyses fall into two groups. The first group tests single-cell data from tissues that contain plasma cells, through the marker ratio, repertoire and load of Ig in non-B cells, the sensitivity of these measures, the effect of suspension type, the Ig-high malignant state in single cells, pooled runs that include blood cells and the small cell lung cancer libraries of the original claim. The second group removes or marks plasma-cell RNA, through cultured cell lines, xenografts whose host plasma cells differ in species and the chromatin of the Ig loci. For every analysis, the measure, the minimum numbers of cells and samples, and the rule that classifies the outcome as consistent with ambient RNA, consistent with intrinsic Ig or inconclusive were fixed in advance (Table 1). Partial data were available for seven of these criteria: epithelial results of 17 datasets (126 samples) for the five-class criteria, the marker summary of one library for the small cell lung cancer criteria, Ig-high fractions of eight Smart-seq2 samples of the extended single-cell lung cancer atlas (LuCA) for the plate-based criteria, Ig counts of seven xenograft samples for the xenograft criteria, the intensities of one Ig variable gene and one T-cell receptor gene in four non-lymphoid lines for the cell-line criteria, the Ig RNA-protein correlation for the rule on its reference distribution, and the cell-line result for the choice of the heavy-chain element as the primary readout in tumours. The assignment of cell-type labels to classes was defined after results under another assignment were known, and Supplementary Note 1 lists the outcomes that differ between the two. The doublet analysis was classified as mixed when it met neither the ambient nor the doublet criterion in full. Post hoc analyses are labelled exploratory and carry no decision rule. The single-cell measures use unique molecular identifier (UMI) counts without normalisation or ambient correction, because ambient RNA is the quantity under study. Read counts of Smart-seq2 libraries, which carry no UMIs, were used in the same way in the atlases and in LuCA. Only public, de-identified data were reanalysed and no participants were recruited, so ethics approval was not required.

**Figure 1.**
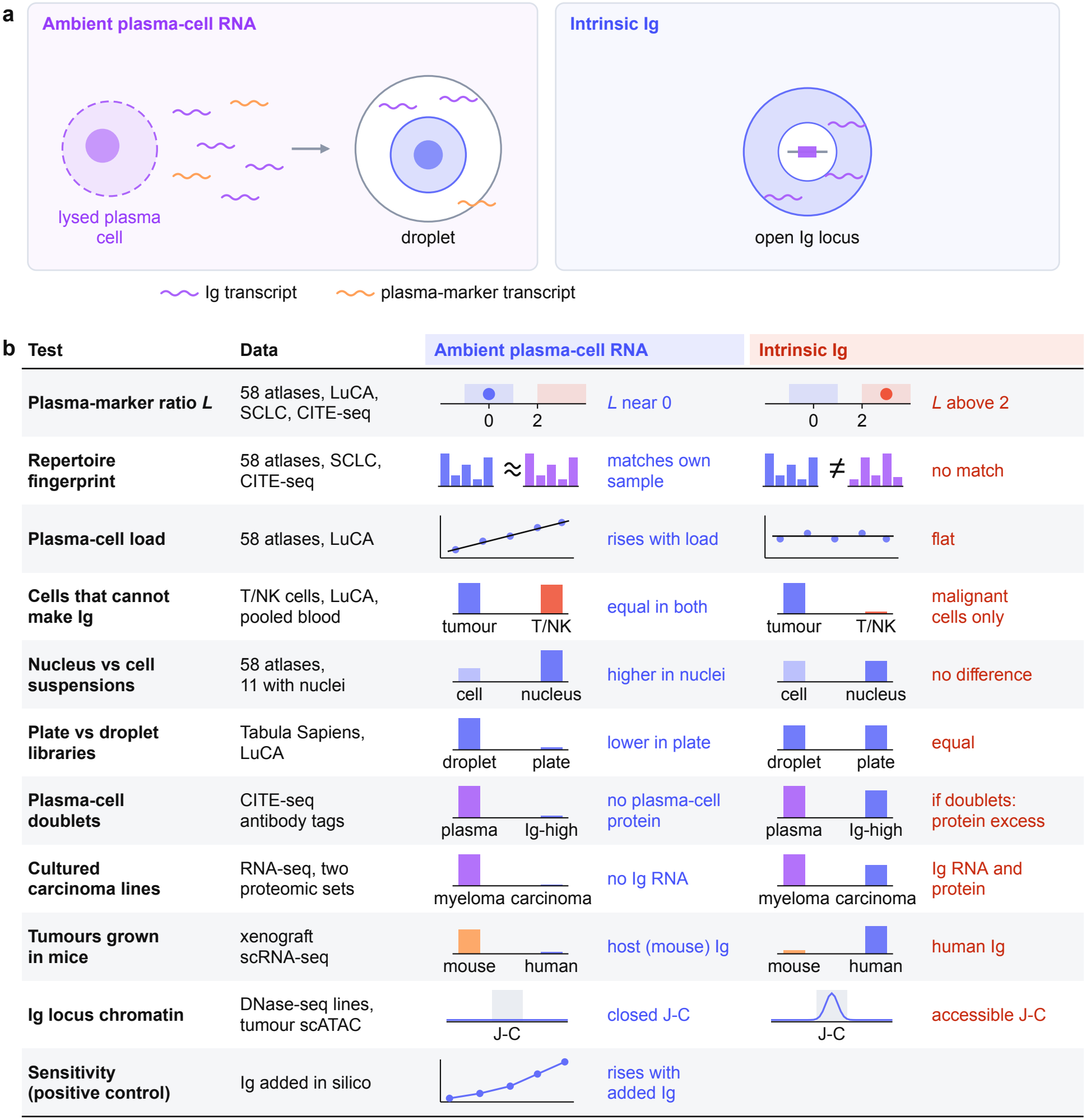
Study design. **a** Two possible sources of immunoglobulin (Ig) transcripts in a droplet that contains a non-B cell. In the ambient source (left), plasma cells release RNA into the cell suspension, and this cell-free RNA enters every droplet. It carries Ig together with the plasma-cell markers JCHAIN, MZB1, DERL3 and TNFRSF17. In the intrinsic source (right), the non-B cell transcribes Ig from its own Ig locus. Intrinsic Ig would come without plasma-marker RNA, would carry a repertoire of its own, would not depend on the plasma-cell load of the sample, would persist in cultured lines and xenografts and would require accessible Ig joining-constant (J-C) elements. **b** Each row is one test, with the data used and a schematic of the readout expected under each source. In the first row, the point marks *L* and the shaded intervals the ambient (around 0) and intrinsic (above 2) ranges. ≈ and ≠ mark repertoires that match or differ, and orange bars mark mouse Ig. The positive control (last row) calibrates the first three tests. For plasma-cell doublets, the right column shows the readout expected for doublets rather than for intrinsic Ig. T and NK, T and natural killer cells. RNA-seq, RNA sequencing. DNase-seq, DNase I hypersensitivity sequencing. LuCA, lung cancer atlas. SCLC, small cell lung cancer. CITE-seq, cellular indexing of transcriptomes and epitopes by sequencing. scATAC-seq, single-cell assay for transposase-accessible chromatin.

**Table 1.** Tests, criteria fixed in advance and outcomes. *L*, plasma-marker ratio as log2 difference from the plasma cells of the same sample. *D*, plate minus droplet ratio of class to plasma-cell Ig CPM in log_10_ units. ρ, Spearman correlation. CPM, counts per million UMIs. TPM, transcripts per million. T and NK, T and natural killer cells. J-C, joining-constant element. LuCA, lung cancer atlas. CITE-seq, cellular indexing of transcriptomes and epitopes by sequencing. scATAC-seq, single-cell assay for transposase-accessible chromatin. ENCODE, Encyclopedia of DNA Elements. Ratio to T and NK, log2 ratio of Ig-high rates of malignant and T and NK cells within UMI quartiles. Own-match, percentage of samples, runs or libraries whose Ig repertoire is most similar to their own plasma cells. Load slope, change in log_10_ Ig CPM per tenfold change in plasma-cell Ig load. Met and not met refer to the criterion for an ambient source.

| **Test** | **Data** | **Criterion for an ambient source** | **Outcome** |
|---|---|---|---|
| Epithelial *L* and repertoire | 54 atlases, 887 samples (47 atlases, 880 samples for repertoire) | own-match at least 70% with *P* < 0.001 and median *L* within 1, in three tissues | own-match 42.8% (chance 5.3%), median *L* −0.07, one tissue, inconclusive |
| *L* and load slope, five classes | 5,020 sample-class units | median *L* within 1, slope 0.5 to 1.5 | median *L* −0.32 to −0.01, slopes 0.59 to 0.72, met |
| Positive control | 887 samples | median *L* above 2 and slope below 0.5 at ten multiples | *L* 2.92 and 2.91, slopes 0.15 and 0.16, met |
| Nucleus vs cell | 58 atlases with evaluable units (9 with nucleus samples) | epithelial contrast above 1 with *P* < 0.001, positive in three classes | 1.08 with *P* = 0.0044, positive in five classes, inconclusive |
| Ig-high malignant cells | LuCA, 90 samples | ρ above 0.5 with *P* < 0.001, ratio to T and NK and *L* within 1 | ρ 0.63, ratio −0.05, *L* 0.48, met |
| Four-gene definition | LuCA, 90 samples | as above | met at 300, 1,000 and 3,000 CPM |
| Lymph node metastasis | LuCA, 90 samples | site effect reduced by at least 50%, same direction in T and NK | reduced by 75% with sign reversal, same direction, met, imprecise |
| Doublets | LuCA, 71 samples (55 for the UMI difference within samples) | doublet-like Ig at most 0.1, UMI ratio within 0.5 of T and NK | 0.000, difference of medians −1.02 (within samples −0.94), mixed |
| Blood vs tumour T and NK | CITE-seq, 11 runs | own-match at least 80%, Ig ratio within 1 | 100%, ratio 0.07, met |
| Plate vs droplet, matched pairs | Tabula Sapiens, 8 donor-tissue pairs from 4 donors | median *D* at most −1, below 0 in 80%, reference within 0.5 | −2.73, 8 of 8, reference 0.39, met |
| Plate vs droplet, tumour | LuCA, 9 plate and 54 droplet donor-tissue units | difference of medians at most −1 | −1.71, met |
| Protein doublet test | CITE-seq, 20 runs (CD138 in 15) | CD138 excess at most 0.05 | CD138 excess 14.4 in two sample units, formally in the doublet range, but tag not specific for plasma cells, not interpretable. CD38 excess 0.003 to 0.006 |
| Small cell lung cancer libraries | 10 libraries, 3 patients | *L* within 1 in two patients, own-match at least 70%, ASCL1 contrast at most 1 log2 unit below the CD3E contrast | *L* within 1 in one patient, own-match 86%, inconclusive |
| Carcinoma lines | 742 lines with RNA, two proteomics sets | Ig RNA below 1% of myeloma, protein not tied to RNA | 1.20 vs 12,808 TPM, ρ 0.05 and −0.03, met |
| RNA-protein reference | two proteomics sets | Ig below 5th percentile of matched genes | tandem mass tag 3rd percentile, met. Data-independent acquisition 37th percentile, not met |
| Xenografts | 43 samples, 7 series | mouse Ig at most 5 CPM without host B cells, mouse share at least 0.8, human Ig below 29 CPM | 0.05 CPM, no sample with 20 mouse plasma cells, human Ig 0.07 CPM, inconclusive |
| Ig locus chromatin | ENCODE, 125 lines | B-line rate at least 80%, carcinoma rate at chance | B lines 29%, carcinoma 0%, inconclusive |
| Heavy-chain J-Cµ in tumour cells | scATAC-seq, 4 colorectal cancers | epithelial at most 0.5 log2 above T and NK, below 25% of B | 4 of 4 tumours, closed |
| Kappa and lambda J-C in tumour cells (exploratory) | scATAC-seq, 4 colorectal cancers | as above | kappa open in 3 of 4, lambda inconclusive |

### Atlas data

The atlas analyses used datasets of CELLxGENE Census release 2025-11-08 (29), which harmonises public atlases such as those of the Human Cell Atlas (30) with ontology-based cell-type labels. Datasets were eligible when they contained at least 50 plasma cells and 500 epithelial cells, enough for several samples to reach the per-sample minimums below, which gave 60 datasets. Two of them, which contained no Ig counts in any cell class, plasma cells included, were excluded post hoc. With both datasets included, median *L* of the five classes was −0.23 to 0.08, the load slopes were unchanged and the classification was the same. Of the remaining 58, 55 contained droplet libraries, two were generated only on microwell platforms (BD Rhapsody and microwell-seq) and one only with the plate-based CEL-seq2 method. Three of the 55 also contained Smart-seq2 libraries. In an exploratory analysis, the epithelial measures were recomputed without the three datasets that lacked droplet libraries. Only cells marked as primary data were used, so that cells shared between datasets were counted once, and raw UMI counts were used wherever a dataset provided them. A sample was the cells of one donor in one dataset, subdivided by library or sample identifier where the dataset recorded one. Cell-type labels defined seven classes: plasma cells (plasma cells and plasmablasts), other B cells, epithelial cells (all epithelial types, including ciliated, secretory, glandular, urothelial and neuroendocrine cells, and the malignant cells of carcinomas), T and natural killer (NK) cells including intraepithelial lymphocytes and helper T-cell subsets, fibroblasts and other stromal cells, endothelial cells, and myeloid cells (monocytes, macrophages including tissue-resident types, dendritic cells, mast cells and granulocytes). Other labels, such as muscle, neural and trophoblast cells and the malignant cells of lymphoma, glioma and melanoma, counted only towards the total UMIs of a sample. The class of every label is listed in the code repository. In a sensitivity analysis, the epithelial class was restricted to the cell types named in the analysis plan, which do not include ciliated, secretory, glandular and urothelial cells (Supplementary Note 1). Each sample took the tissue and disease of the majority of its cells, and samples were classed as cancer when the disease was a neoplasm or when they contained malignant cells. The 58 datasets held 16.3 million cells from 4,230 samples, with a median of 142,647 cells per dataset (range 10,352 to 1.93 million). Among them were 4.30 million epithelial cells, 0.63 million of which were annotated as malignant, 3.63 million T and NK cells, 2.75 million myeloid cells, 1.51 million fibroblasts, 0.97 million endothelial cells, 0.85 million other B cells and 0.32 million plasma cells (Supplementary Table S1).

### Ig, plasma-marker and load measures

All measures were computed on UMIs summed over the cells of one class *c* in one sample *s*. Ig*_c,s_* denotes the UMIs of the Ig constant-region genes (IGHG1 to IGHG4, IGHA1, IGHA2, IGHM, IGHD, IGHE, IGKC, IGLC1 to IGLC3, IGLC7 and IGLL5), PM*_c,s_* the UMIs of the plasma-marker genes JCHAIN, MZB1, DERL3 and TNFRSF17, and *U_c,s_* all UMIs. IGHD, IGHE and IGLL5, which contribute few transcripts, were not available in every resource. The gene set excluded IGLL5 in the pooled-run and small cell lung cancer data, IGHE and IGLL5 in the LuCA analyses of doublets, gene definitions and tumour sites, and IGHD, IGHE and IGLL5 in cell lines and xenografts. The Ig level, in counts per million UMIs (CPM), was

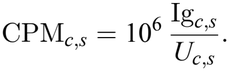

The plasma-marker ratio compares the Ig-to-marker ratio of a class with that of the plasma cells *p* of the same sample,

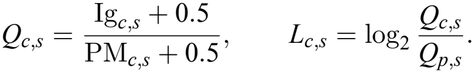

The pseudocount of 0.5 keeps *Q* defined when a class has no marker UMIs and shrinks ratios built on few UMIs towards 1. Ambient Ig, which arrives with the marker transcripts of plasma cells, gives *L* near 0, and Ig made without the plasma-cell programme gives *L* > 0 (Supplementary Figure S1a). In an exploratory analysis, *L* was recomputed with each of the four marker genes left out in turn.

The plasma-cell Ig load of a sample was the share of all its UMIs that were Ig UMIs of plasma cells,

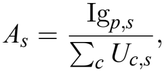

with the sum over all cells of the sample (Supplementary Figure S1b).

The repertoire of a class was the vector *v_c,s_* of square-root-transformed UMIs of all Ig constant and variable genes, a transformation that limits the weight of the few most abundant genes. For the epithelial cells *e* of sample *s*, the cosine similarity with the plasma cells of the same sample was ranked against the cosine similarities with the plasma cells of every other evaluable sample of the same dataset. The rank was 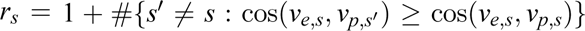, which counts ties against the own sample, and the sample was an own match when *r_s_*= 1 (Supplementary Figure S1c). With *n_s_* samples compared, the chance of an own match was 1*/n_s_*. The number of own matches *X* was compared with its null distribution, the sum of independent Bernoulli variables *Z_s_* with probabilities 1*/n_s_*, by the exact upper tail *P*(∑*_s_ Z_s_ ≥ X*). Samples whose dataset contained no other evaluable sample were not ranked.

### Tests in the atlases

Samples were evaluable for the epithelial analysis when they contained at least 20 plasma cells, which gives a stable plasma-cell reference ratio, and at least 50 epithelial cells with at least 20 epithelial Ig UMIs, which keeps the epithelial ratio above counting noise. In the analysis across classes, a class entered a sample when it had at least 20 cells and the sample had at least 20 plasma cells. The 887 evaluable samples held 5.4 million cells, among them 1.44 million epithelial and 0.24 million plasma cells. Samples without plasma cells and without other B cells formed the plasma-free reference, with the same minimum of 20 cells per class (457 samples for epithelial cells, 251 for T and NK cells, 236 for fibroblasts, 232 for endothelial cells and 292 for myeloid cells).

Dependence on the load was estimated for each class by the within-dataset regression

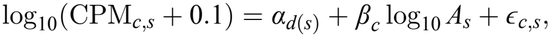

where *d*(*s*) is the dataset of sample *s* and *α_d_* a dataset fixed effect that removes differences in depth and processing between datasets. The offset of 0.1 CPM keeps samples without Ig UMIs on the logarithmic scale. Samples with *A_s_* = 0 (27 sample-class units) were excluded from the regression. *β_c_* was estimated by ordinary least squares on values centred within datasets, its standard error was 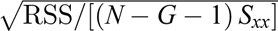, with RSS the residual sum of squares, for *N* samples in *G* datasets with *S_xx_* the within-dataset sum of squares of log_10_ *A_s_*, and the 95% confidence interval (CI) was 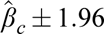 standard errors. Ambient Ig predicts *β_c_* near 1, proportional scaling with the plasma-cell RNA in the suspension, and intrinsic Ig predicts *β_c_* near 0.

The criteria for an ambient source in epithelial cells were an own-match rate of at least 70% with *P* < 0.001 and a median *L* between −1 and 1, a range of twofold around the plasma-cell ratio, in at least three tissues including cancer. Across classes, every class with at least 30 samples had to show a median *L* between −1 and 1 and a slope between 0.5 and 1.5 with a 95% CI excluding 0. Intrinsic Ig was defined as a median *L* above 2, a fourfold excess of Ig over the plasma-cell ratio, in cancer epithelium together with own-match at no more than twice the chance rate.

### Positive control

The positive control tested whether the atlas measures detect Ig made without the plasma-cell programme when ambient Ig is present. For every evaluable sample, *m × M_e_ × U_e,s_/*10^6^ Ig UMIs were added to the epithelial counts, where *M_e_* is the median epithelial Ig CPM of the evaluable samples, with *m* of 0.3, 1, 3, 10 and 30 spanning the observed level (Supplementary Figure S1d). The added UMIs carried no plasma-marker UMIs and were distributed over the Ig constant and variable genes in proportion to one of two profiles. The monoclonal profile placed each family of the pooled atlas plasma-cell profile (heavy constant, light constant, heavy variable and light variable genes) on its most abundant gene (IGHA1, IGKC, IGHV3-23 and IGKV3-20), as a tumour clone would. The foreign profile was the pooled plasma-cell profile of a different dataset, a repertoire unrelated to the sample. *L*, own-match and the epithelial load slope were recomputed at each *m*, with *L* and the slope based on the constant-region part of the added UMIs. The tests were classed as sensitive if, for both profiles, median *L* exceeded 2 and the slope fell below 0.5 at *m* = 10.

### Suspension type

Nucleus preparations release cytoplasmic RNA into the suspension, which predicts more ambient Ig relative to the plasma cells in nucleus than in cell samples. Each sample took the suspension type of the majority of its cells. Relative Ig was Δ*_c,s_* = log_2_(CPM*_c,s_/*CPM*_p,s_*), with 0.5 added to the Ig UMIs of class *c*. For each class, nucleus and cell samples were compared by the difference of median Δ and a two-sided Mann-Whitney test with the normal approximation and tie correction, over all samples and within tissues that contained at least three samples of each type. The criteria for an ambient source were a difference above 1 log2 unit with *P* < 0.001 in epithelial cells and a positive difference in at least three of the five classes. A contrast between −0.5 and 0.5 in epithelial cells, with at least 30 nucleus samples, defined an intrinsic source.

### LuCA analyses

LuCA (31) was analysed at the level of single cells, with the author cell-type labels and the cells marked as primary data (923,130 cells). Samples were evaluable with at least 50 malignant cells and 50 T and NK cells, so that per-sample fractions rest on enough cells, and at least 10 plasma cells. A cell was Ig-high when its Ig constant CPM was at least 1,000, with 300 and 3,000 CPM as alternatives. The original study defined Ig-high clusters of malignant cells by overexpression of IGHG1, IGHG4, IGHG2 or IGHA1 (18). A four-gene definition for single cells, a CPM of at least the same thresholds for any one of these genes, was analysed in parallel and was used for the comparison of sites. The fraction of Ig-high malignant cells was correlated with *A_s_* across samples by the Spearman correlation.

Because a CPM threshold depends on the UMIs of a cell, Ig-high rates of malignant and T and NK cells were compared at matched depth. Cells of both classes in a sample were divided at the quartiles of their pooled UMI counts. In each quartile *q* with at least 10 cells of each class, the Ig-high proportions were estimated as 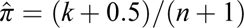 for *k* Ig-high cells among *n*, which avoids zero proportions, and the sample ratio was

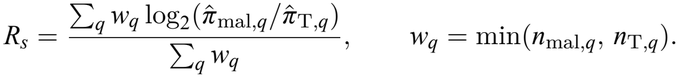

The subscripts mal and T denote malignant and T and NK cells. The steps are shown in Supplementary Figure S2a. *L* of Ig-high malignant cells was computed against the plasma cells of the sample when a sample had at least five Ig-high malignant cells. A Spearman correlation above 0.5 with *P* < 0.001 and medians of *R_s_* and of *L* between −1 and 1 defined an ambient explanation, and medians of both above 2 an intrinsic source. CD274 detection was compared between Ig-high and Ig-low cells within the same UMI quartiles, in malignant and in T and NK cells.

Sample site (primary tumour, lymph node metastasis, other metastasis or normal tissue) was taken from the author annotation of origin and tissue. The number of Ig-high malignant cells of each sample, out of its malignant cells, was modelled by binomial regression with a logit link, first with indicators of site against primary tumours and then with log_10_ *A_s_* and the logit of the smoothed Ig-high proportion of T and NK cells, (*k* + 0.5)/(*n* + 1), as additional covariates. The reduction of a site effect was 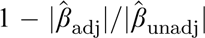, and a reduction of at least 50% for lymph node metastases, with a site difference of the same direction in T and NK cells, defined an explanation by ambient RNA. Because platforms differ in ambient RNA, the models were also fitted to samples from 10x Genomics libraries alone, and 95% intervals of the log odds ratios were taken from 2,000 resamples of whole samples within each site (exploratory).

A plasma-tumour doublet carries the Ig of a whole plasma cell, and an ambient contribution is a small fraction of it. For each sample, the doublet measure was the fraction of Ig-high malignant cells whose Ig UMIs reached 10% of the median Ig UMIs of the plasma cells of the sample (Supplementary Figure S2b). Depth was compared as the log2 ratio of the median UMIs of Ig-high to Ig-low cells, in malignant and in T and NK cells. A median doublet measure of at most 0.1 with a median malignant depth ratio within 0.5 log2 units of the median T and NK ratio defined an ambient explanation, and a median doublet measure of at least 0.5 with a malignant depth ratio of at least 0.5 defined doublets. In an exploratory analysis, the dispersion of depth was the standard deviation of log2 UMIs per cell, in malignant and in T and NK cells of each sample.

### CITE-seq cohort

The part of the cohort GSE154826 (32) that was profiled by cellular indexing of transcriptomes and epitopes by sequencing (CITE-seq) comprised 20 droplet runs, each pooling hashtag-labelled tumour, non-involved lung and, in 11 runs, blood samples of one patient, with sample identities from the series annotation. In the nine runs without blood samples, the authors had enriched tissue suspensions for CD45-positive cells, and epithelial cells in these runs are those that remained. In the 11 runs with blood samples, dead cells had been depleted from tissue suspensions without CD45 enrichment. All barcodes of each run were analysed, so that empty droplets remained available. Barcodes with at least 500 RNA UMIs were taken as cells. A cell was assigned to the sample of its most abundant hashtag when that hashtag had at least 10 counts and at least twice the counts of the second, or when it had at least 10 counts and the two most abundant hashtags belonged to the same sample. Cells with fewer than 10 counts of the most abundant hashtag were left unassigned. These and the remaining cells, which were treated as cross-sample doublets, were excluded, as were mouse cells added as a spike-in. Plasma cells had at least 5 plasma-marker UMIs and at least 100 Ig constant UMIs, and other cells took the class with the largest sum of class marker UMIs, with a minimum of 3. The class markers were EPCAM, KRT8, KRT18, KRT19, SFTPC, AGER, SCGB1A1 and PIGR for epithelial cells, CD3D, CD3E and NKG7 for T and NK cells, LYZ, CD68, CD14 and C1QA for myeloid cells, COL1A1, DCN and LUM for fibroblasts, PECAM1, VWF and CLDN5 for endothelial cells, and CD79A and MS4A1 for B cells. The 20 runs gave 208,525 classified cells, among them 38,624 epithelial, 22,178 T and NK and 19,815 plasma cells.

Within each run with at least 20 blood T and NK cells and 10 tissue plasma cells (Supplementary Figure S2c), the Ig CPM of blood and tumour T and NK cells was compared as a log2 ratio, and the repertoire of blood T and NK Ig was ranked as above against the tissue plasma cells of the same run and of every run of the other patient with blood samples. In exploratory analyses, the runs of all seven other patients of the cohort were included, and the comparison was repeated with stricter assignment rules: a leading hashtag at least ten times the second, at least 6 class marker UMIs, and an Ig constant share of at least 5% of UMIs in plasma cells, each alone and all together. A pool shared within the run was concluded if own-match reached 80% and the median log2 ratio lay between −1 and 1, and a median log2 ratio below −2 defined Ig specific to the sample of origin. *L* was computed for every class with at least 20 cells in runs with at least 10 tissue plasma cells. In an exploratory analysis, barcodes with 10 to 100 RNA UMIs, too few for a cell, formed the ambient profile of each run, and *L* of this profile and of epithelial and T and NK cells was computed against it.

Antibody tag shares were tag counts divided by all antibody tag counts of the cell, excluding hashtags. For the protein doublet test, Ig-high cells had Ig constant CPM of at least 1,000, and samples and classes with at least 5 Ig-high and 20 Ig-low cells entered. The excess of a tag in Ig-high cells, relative to the excess in plasma cells,

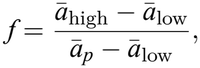

was computed with *ā* the mean tag share and *p* the plasma cells of the run, when *ā_p_* > *ā_low_*. Doublets predict *f* near 1 and ambient RNA predicts *f* near 0. CD138 was the primary tag, CD38 and CD27 were secondary tags, and the criterion for an ambient explanation was an absolute median excess of CD138 of at most 0.05 in epithelial and in T and NK cells. A median excess of at least 0.3 defined doublets. IgG4 and PD-L1 tag shares were compared between epithelial cells with IGHG4 CPM of at least 1,000 and other epithelial cells as log2 ratios of the means.

### Plate-based and droplet libraries

Cells of Tabula Sapiens from donors with Smart-seq2 libraries and all cells of LuCA were taken from CELLxGENE Census release 2025-11-08 as raw counts, with the author cell-type labels and the cells marked as primary data. Plate units comprised Smart-seq2 cells and droplet units comprised cells from 10x Genomics assays, pooled by donor, tissue and platform. Malignant cells formed the epithelial class in LuCA. Smart-seq2 counts are reads rather than UMIs, and the measure was therefore a ratio within each unit,

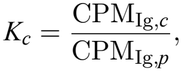

with Ig constant CPM pooled over cells of class *c* (epithelial or T and NK) and over the plasma cells *p* of the same unit. Units required at least 10 plasma cells and 20 epithelial cells. In Tabula Sapiens, the difference 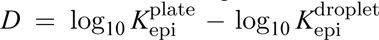 was computed for each donor and tissue with units on both platforms (Supplementary Figure S2d). The summed CPM of EPCAM, KRT8, KRT18 and KRT19 in epithelial cells served as a reference for comparability of the platforms. A median *D* of at most −1, with *D* below 0 in at least 80% of at least four pairs and a median absolute reference difference of at most 0.5, defined a source that depends on the shared suspension. A median *D* between −0.3 and 0.3 defined a source independent of the platform. In LuCA, log_10_ *K* of malignant cells was compared between plate and droplet units by the Mann-Whitney test, with the same thresholds applied to the difference of medians.

### Small cell lung cancer libraries

The ten scRNA-seq libraries of PRJNA903556 (17) were reanalysed from the deposited alignments, which keep the cell barcode and UMI of each read. Reads were retrieved from the regions of Ig constant and variable genes, plasma-marker genes and lineage marker genes (Ensembl release 110, GRCh38), extended by 2 kb, and counted per barcode when the genomic span of the alignment, introns included, overlapped annotated exons of exactly one of these genes, for primary alignments with mapping quality 255, the value of uniquely aligned reads, with UMIs counted once per gene. Total UMIs per barcode cannot be recovered from these regions. Cells were therefore barcodes with at least 10 UMIs of lineage marker genes or barcodes that met the definition of plasma cells, and barcodes with 1 to 5 UMIs of the gene panel represented the ambient pool. Tumour cells were defined by neuroendocrine markers (INSM1, CHGA, SYP, NEUROD1 and ASCL1), the other classes by their marker genes and plasma cells as in the CITE-seq cohort. The ten libraries gave 71,228 classified cells, among them 9,632 tumour and 2,870 plasma cells. Ig-high tumour cells had at least 20 Ig constant UMIs. An ambient explanation required tumour *L* between −1 and 1 in at least two patients, own-match against the plasma cells of the libraries of other patients in at least 70% of libraries with at least 20 tumour cells, and an ASCL1 contrast between Ig-high and Ig-low tumour cells no more than 1 log2 unit below the CD3E contrast in T and NK cells. An intrinsic source required *L* of Ig-high tumour cells above 2 in at least two patients and an own-match in at most 50% of libraries. In an exploratory analysis, the share of DERL3 among plasma-marker UMIs was computed in tumour and plasma cells of each library, and *L* was recomputed without DERL3, with plasma cells defined by the remaining three markers.

### Cell lines

Ig constant RNA was the summed transcripts per million (TPM) of the Ig constant genes in the RNA sequencing (RNA-seq) data of Cell Model Passports (33), which combine lines sequenced at the Sanger Institute (34) and at the Broad Institute (35). Organoid models were excluded. Ig constant protein was the log2 of the summed intensities of the Ig constant genes quantified in the averaged protein matrix of ProCan-DepMapSanger (36) and in the normalised tandem mass tag data of the Cancer Cell Line Encyclopedia (37). A serum index, the mean of ALB, AHSG and APOA1, measured carryover of serum proteins from culture medium. Liver-derived lines, which can express these proteins, were excluded from this index. Lineages came from the Cell Model Passports annotation, with myeloma and B-cell lymphoma lines as positive controls. Absence of intrinsic Ig required a median Ig RNA of carcinoma lines below 1% of the myeloma median, fewer than 10% of carcinoma lines at 10 TPM or more, and carcinoma Ig protein either at least 6.6 log2 units, the equivalent of 1%, below myeloma lines or uncorrelated with Ig RNA (Spearman ρ below 0.2). At least 30% of carcinoma lines at 10 TPM or more with a correlation of at least 0.3 and *P* < 0.001 defined intrinsic Ig.

Because a weak RNA-protein correlation is common, the Ig correlation was placed within a reference distribution. The same correlation was computed for every protein quantified in at least 100 carcinoma lines with RNA data, and genes whose RNA standard deviation across lines lay between 0.75 and 1.33 times that of Ig formed the matched set, so that the comparison is not driven by differences in RNA variation. The percentile of Ig was its rank among the matched genes, and a percentile below 5 met the criterion. In an exploratory analysis, Ig-locus genes of the ten carcinoma lines with the highest Ig constant RNA were grouped into constant, joining and variable genes and compared with the Ig proteins quantified in the same lines, and Ig constant RNA was read for the lines in which earlier studies reported Ig protein or Ig knockdown (17,18).

### Xenografts

Droplet scRNA-seq series of human carcinoma xenografts whose deposited count matrices contain human and mouse genes were used (38–44). Barcodes with at least 500 UMIs were human cells when mouse UMIs made up less than 10% of their total, mouse cells when human UMIs made up less than 10%, and mixed otherwise, a margin that tolerates reads mapped to the wrong species. Human cells with JCHAIN and MZB1 UMIs and at least 1% Ig constant UMIs were excluded as graft-derived plasma cells. Mouse plasma cells had Jchain UMIs and at least 1% mouse Ig constant UMIs (Ighg1, Ighg2b, Ighg2c, Ighg3, Igha, Ighm, Igkc and Iglc1 to Iglc3). A sample was eligible when its reference contained human IGKC and mouse Igkc and it held at least 300 human cells. Libraries deposited in both GSE164715 and GSE303201, recognised by 96% to 99% shared cell barcodes, were counted once.

Human Ig CPM *H*, mouse Ig CPM *B* and the mouse share *φ* = *B/*(*B* + *H*) were computed over the pooled human tumour cells of each sample. Hosts without B cells, non-obese diabetic mice with severe combined immunodeficiency (NOD/SCID) and their interleukin-2 receptor gamma-chain deficient derivative (NSG), served as the mapping control, and a median *B* of at most 5 CPM in these hosts was required for any conclusion. An ambient source further required *φ* ≥ 0.8 in at least two thirds of samples from nude hosts with at least 20 mouse plasma cells and a median *H* below 29 CPM. Intrinsic Ig required a median *H* of at least 147 CPM, with *φ* below 0.5 in most samples from nude hosts with at least 20 mouse plasma cells. The two thresholds were fixed in advance at 10% and 50% of a reference level of 294 CPM, the median epithelial Ig level of the atlases when the criteria were defined, and correspond to 6% and 33% of the median epithelial level of 450 CPM in the atlases. Seven samples whose Ig counts were known when the criteria were fixed formed a discovery set, and the other 36 samples formed the confirmation set. In the hepatocellular carcinoma series, human Ig was also summarised by gene and by cell, with cells whose UMIs were at least 10% Ig reported separately (exploratory).

### Chromatin accessibility in cell lines

The two elements that carry the intronic enhancers of Ig transcription were defined from Ensembl release 110 (GRCh38): the kappa J-C element from the IGKJ genes to IGKC and the heavy-chain J-Cμ element from the IGHJ genes to the 5′ end of IGHM. Peaks of DNase I hypersensitivity sequencing (DNase-seq) of human cell lines from the Encyclopedia of DNA Elements (ENCODE) (45) were used, one peak set per experiment. An element was accessible in an experiment if an overlapping peak had a signal value at or above the median signal of all peaks of that experiment, a threshold that adapts to the depth of each experiment. A line was accessible when both elements were accessible in at least half of its experiments. Three carcinoma lines without an entry of the same name in Cell Model Passports (8988T, HuH-7.5 and RCC) were classed as carcinoma by their tissue of origin. The chance rate of a line was the fraction of 1,000 pairs of random windows, of the same sizes and on the same chromosomes, in which both windows were accessible, averaged over the experiments of the line. B-cell lines formed the positive control, and closed loci in carcinoma lines required a positive-control rate of at least 80% with a carcinoma rate no more than 0.05 above chance.

### Chromatin accessibility in tumours

Fragments of the single-cell assay for transposase-accessible chromatin (scATAC-seq) of the colorectal cancer series GSE201349 (46) were used with the published cell labels, grouped into epithelial, B-lineage (plasma, memory, naive and germinal centre B cells) and T and NK cells. The four tumours held 23,207 labelled cells (20,409 epithelial, 2,019 T and NK and 779 B-lineage cells). The lambda J-C element, from the IGLJ genes to IGLC7, was added to the two elements above. For group *g* and element *j*, the enrichment was

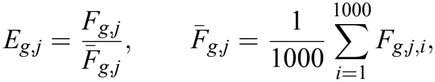

where *F_g,j_* is the number of fragments of group *g* that overlap element *j* and *F_g,j,i_* the number that overlap random window *i*, of the same length and on the same chromosome, placed more than 2 Mb from every Ig element so that the reference reflects background accessibility rather than the locus. *E* was undefined when no fragment overlapped any random window. The heavy-chain J-Cμ element was the primary readout, and the kappa and lambda elements were secondary, exploratory readouts judged by the same rule. The B-lineage group served as positive control, which required *E ≥* 4 and at least twice the T and NK value in three of four tumours. An element was closed in tumour cells when the epithelial log_2_(*E/E*_T_), with *E*_T_ the T and NK value, was at most 0.5 in three of four tumours and epithelial *E* was below 25% of the B-lineage value in every tumour, and open when log_2_(*E/E*_T_) was at least 1 in three of four tumours.

### Statistics and software

All analyses were implemented in Rust (version 1.94), except the comparison of plate and droplet libraries (Python 3.12 with pandas 2.3 and SciPy 1.18), and figures were drawn with plotly (version 5.24). Spearman correlations were tested with 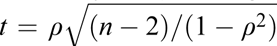, referred to the t distribution with *n −* 2 degrees of freedom, or to the standard normal distribution in the single-cell LuCA analyses. All tests were two-sided except the own-match test, which is one-sided by construction. Rank-based methods were used because Ig counts per million are skewed and contain many zeros and because *L* has heavy tails. Each analysis was classified against numerical criteria fixed in advance for an ambient and for an intrinsic source (Table 1 and the sections above), so the absence of intrinsic Ig was inferred from estimates that lay inside a predicted range or outside a margin, not from a large *P* value. Where a criterion contained a test, its threshold was *P* < 0.001.

Other *P* values are reported as descriptive statistics without adjustment for multiple comparisons, because no classification depended on them. The units of analysis were samples, runs, cell lines or tumours. The data sources overlap in part. LuCA and Tabula Sapiens are among the atlas datasets, 20 of the 90 LuCA samples come from the CITE-seq cohort, and the 11 runs with blood come from two patients. Analyses that share samples were not treated as independent replication.

## Results

### Ig in non-B cells carries the plasma-cell marker ratio and load of its sample

If Ig in a non-B cell comes from plasma-cell RNA in the suspension, it should arrive together with the other abundant transcripts of plasma cells, in the proportions found in plasma cells. The plasma-marker ratio *L* tests this prediction as the log2 difference between the ratio of Ig constant-region to plasma-marker (JCHAIN, MZB1, DERL3 and TNFRSF17) UMIs of a class and that of the plasma cells of the same sample. Ambient Ig keeps the plasma-cell ratio and gives *L* near 0. Ig made without the plasma-cell programme raises *L* well above 0 (Figure 1). The test was applied to 58 single-cell and single-nucleus datasets of CELLxGENE Census (29) with 4,230 samples, most of them from droplet libraries (Materials and Methods).

Epithelial Ig carried the plasma-cell ratio. In the 887 samples from 41 tissues with enough plasma and epithelial cells for the test, which together held 5.4 million cells, epithelial Ig had a median *L* of −0.07 (Table 1), −0.15 in samples from cancer and −0.02 in samples without cancer, and 69% of samples lay within one log2 unit of the plasma cells. The value was near 0 in tissues with many samples, such as lung (−0.13, 316 samples), breast (−0.02, 126) and intestine (0.06, 119). It was negative in uterus (−5.36, 11 samples), ovary (−6.84, 8) and omentum (−5.45, 7), where plasma-marker transcripts exceeded the amount expected from Ig. Cells that do not make Ig gave the same value. Under the wider eligibility of the five-class analysis (Materials and Methods), median *L* was −0.10 in epithelial cells, −0.16 in T and NK cells, −0.11 in fibroblasts, −0.01 in endothelial cells and −0.32 in myeloid cells, and between 58% and 67% of samples in each class lay within one log2 unit of the plasma cells (Figure 2a). Across four orders of magnitude of Ig abundance, the Ig of each class stayed close to the amount expected from its plasma-marker transcripts (Supplementary Figure S3). Leaving out MZB1, DERL3 or TNFRSF17 in turn changed the median *L* of each class by at most 0.30 log2 units, and leaving out JCHAIN lowered it by 0.72 to 1.22 units (exploratory). Without JCHAIN, median *L* lay below the ambient range in epithelial cells (−1.20), fibroblasts (−1.11), myeloid cells (−1.17) and T and NK cells (−1.38) and within it in endothelial cells (−0.72). The result did not depend on the few datasets without droplet libraries. Without them, median epithelial *L* was −0.07 (852 samples). In the two datasets generated only on microwell platforms, it was −0.12 (31 samples), and in the CEL-seq2 dataset 1.15 (four samples).

**Figure 2.**
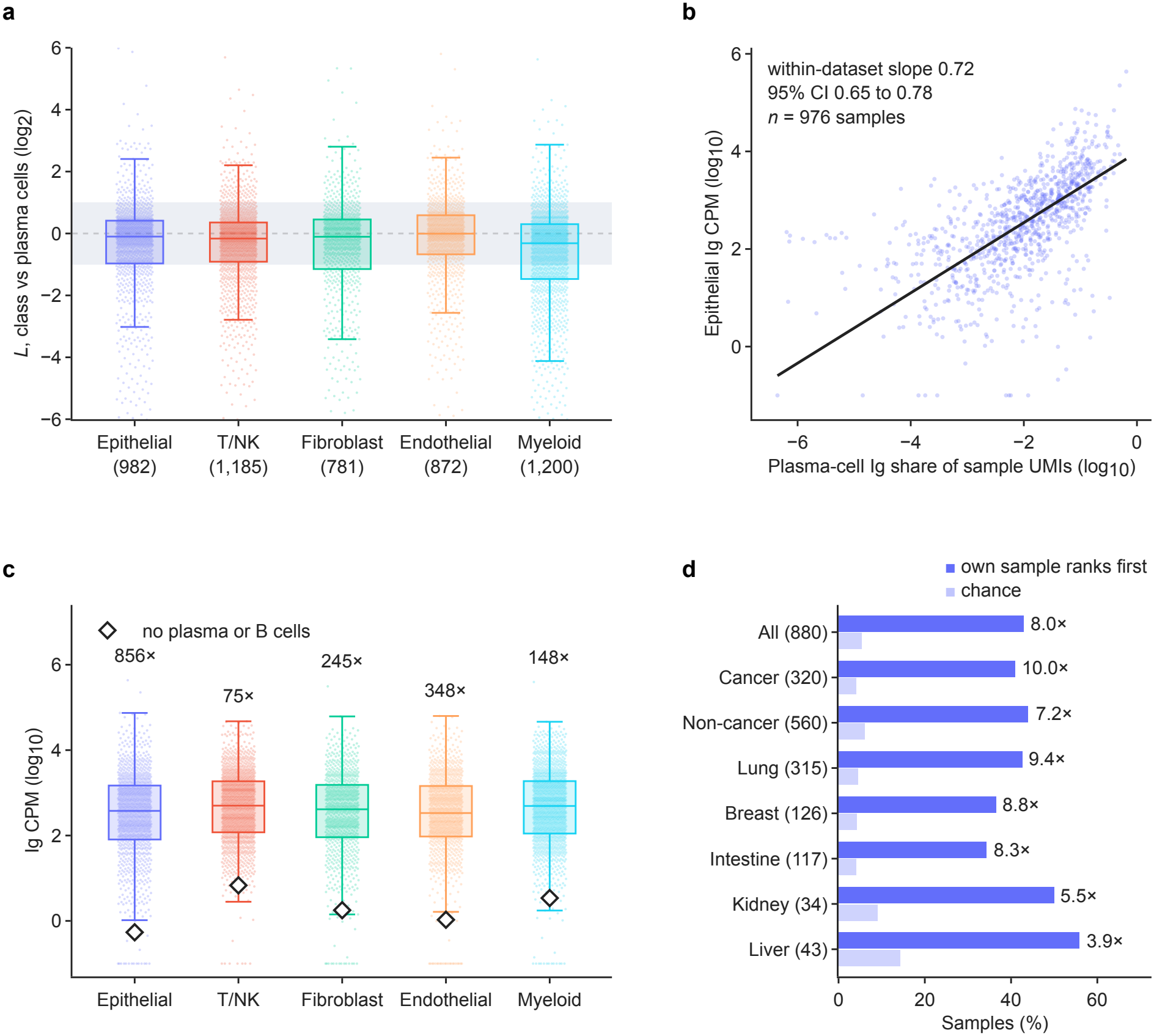
Ig in non-B cells of 58 atlases. **a** Plasma-marker ratio *L* of five non-B cell classes. *L* is the log2 difference between the ratio of Ig to plasma-marker transcripts in a class and the same ratio in the plasma cells of the sample, so that *L* = 0 (dashed line) means the plasma-cell ratio. The shaded band marks the ambient range, *L* between −1 and 1. Numbers in parentheses are sample-class units. The axis is limited to *L* between −6 and 6, and 121 of 5,020 units lie outside it but are included in the box plots. **b** Epithelial Ig counts per million unique molecular identifiers (CPM) against the plasma-cell Ig share of all UMIs of the sample, one point per sample. The line shows the within-dataset slope, given with its 95% confidence interval (CI) and the number of samples. Samples without epithelial Ig lie on the lowest row. **c** Ig CPM of non-B classes. Box plots show samples with at least 20 plasma cells, and diamonds show the median of samples without plasma and B cells. The number above each class is the ratio of the two medians. **d** Percentage of samples in which the epithelial Ig repertoire is most similar to the plasma cells of the same sample (dark bars), with the percentage expected by chance (light bars). The number beside each pair is the ratio of the two, and numbers in parentheses are samples. In all panels, box plots show the median and interquartile range, whiskers extend to the furthest value within 1.5 times the interquartile range, and points are individual units. T and NK, T and natural killer cells.

Ambient Ig should also rise with the amount of plasma-cell RNA in the suspension. This amount was measured as the plasma-cell Ig load, the share of all UMIs of a sample that were Ig UMIs of plasma cells, and Ig levels as CPM. Within datasets, a tenfold higher plasma-cell Ig load was associated with a 10^0.72^-fold higher epithelial Ig CPM (slope 0.72, 95% CI 0.65 to 0.78, Figure 2b). The slopes were 0.62 (0.57 to 0.67) in T and NK cells, 0.66 (0.58 to 0.73) in fibroblasts, 0.65 (0.58 to 0.72) in endothelial cells and 0.59 (0.53 to 0.65) in myeloid cells. When plasma cells were absent, Ig almost disappeared. In samples without plasma and B cells, median Ig CPM was 0.4 in epithelial cells, 6.7 in T and NK cells, 1.7 in fibroblasts, 1.0 in endothelial cells and 3.3 in myeloid cells, compared with 336 to 501 in the same classes of samples with plasma cells (Figure 2c). The marker ratio and the load dependence together met the criterion fixed in advance for an ambient source in all five classes.

Ambient Ig should also carry the antibody repertoire of the plasma cells of its own sample. The repertoire of epithelial Ig, built from Ig constant and variable genes, was more similar to the plasma cells of its own sample than to those of any other sample of the dataset in 377 of 880 samples (42.8%), against 5.3% expected by chance (*P* = 7.0 × 10^−279^, Figure 2d). The own-match rate exceeded chance in cancer and non-cancer samples (Supplementary Note 1) and in every tissue with at least 40 samples. It fell short of the 70% fixed in advance, one tissue rather than the required three met all epithelial criteria, and the repertoire analysis was inconclusive. The pattern fixed in advance for intrinsic Ig, a median *L* above 2 in cancer epithelium with own-match at no more than twice chance, was not found.

### The tests detect Ig made without the plasma-cell programme

A ratio near 0 could also arise if the tests were insensitive to a modest intrinsic signal added to a large ambient one. To estimate their sensitivity, Ig without plasma-cell markers was added in silico to the epithelial cells of every evaluable sample at multiples of the median epithelial Ig CPM of 450, with a monoclonal profile or with the pooled plasma-cell profile of another dataset (Figure 3a to c). At the observed level (one multiple), median *L* rose from −0.07 to 0.79 with the monoclonal and 0.83 with the foreign profile, and the load slope fell from 0.72 to 0.37. At ten multiples, median *L* reached 2.92 and 2.91, the load slope fell to 0.15 (0.13 to 0.16) and 0.16 (0.14 to 0.17), and own-match fell from 42.8% to 10.6% and 12.0%. This met the sensitivity criterion fixed in advance.

**Figure 3.**
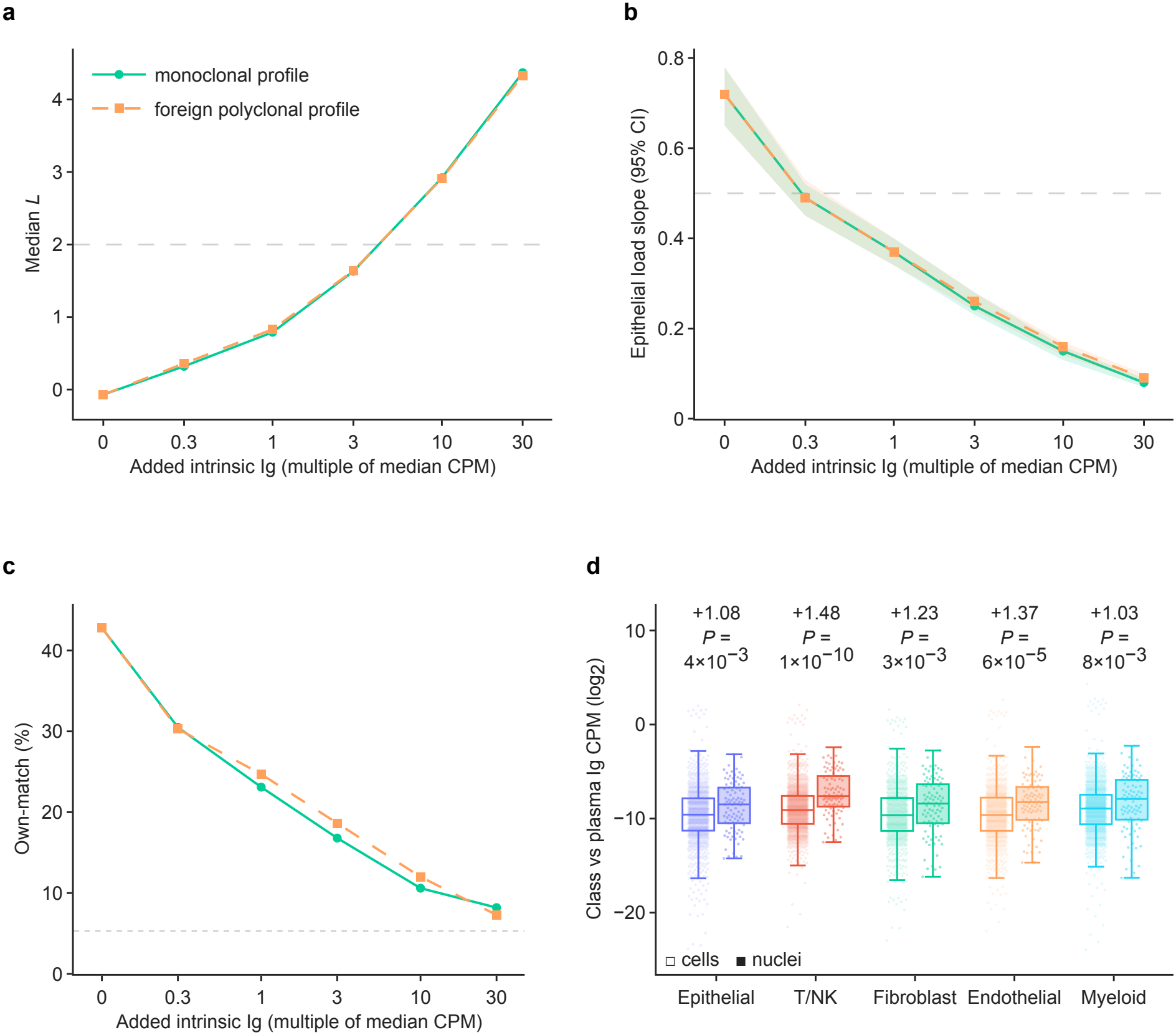
Sensitivity of the tests and suspension type. **a to c** Ig without plasma-cell markers was added in silico to the epithelial cells of every sample, in multiples of the median epithelial Ig CPM, with a monoclonal profile (circles, solid line) or the polyclonal profile of another dataset (squares, dashed line). The panels show the median *L* (**a**), the epithelial load slope with its 95% CI as a ribbon (**b**) and the own-match rate (**c**). The dashed grey lines mark *L* = 2, the threshold for intrinsic Ig (**a**), and a slope of 0.5, the lower bound of the ambient range (**b**). The dotted line in (**c**) marks the own-match rate expected by chance (5.3%). **d** Ig CPM of non-B classes relative to the plasma cells of the same sample, in cell suspensions (open boxes) and nucleus suspensions (filled boxes), one point per sample. Above each pair are the difference of medians in log2 units and the two-sided Mann-Whitney *P* value. Box plots and abbreviations as in Figure 2.

### Relative Ig in nucleus suspensions is higher in kidney and liver but not in lung epithelium

The ambient RNA of nucleus preparations includes cytoplasmic transcripts, as shown in brain and kidney (25,47), and nuclei contain only part of the cellular mRNA with a larger intronic fraction, as measured in mouse cortex (48). Ambient Ig therefore predicts more Ig in non-B nuclei relative to plasma nuclei than in the corresponding whole cells, whereas Ig made by the non-B cell predicts no difference. Eleven of the 58 datasets contained nucleus suspensions, which are used to profile frozen tissue (49), and nine of them had evaluable nucleus samples. Relative Ig was measured as the log2 ratio of class Ig CPM to plasma-cell Ig CPM. It was 1.08 log2 units higher in epithelial nuclei than in epithelial cells (94 nucleus and 882 cell samples, *P*= 4.4 × 10^−3^) and 1.38 units higher within kidney, liver and lung, the tissues with both preparations (*P* = 1.8 × 10^−3^, Figure 3d). The difference was positive in all five classes, from 1.03 in myeloid cells to 1.48 in T and NK cells. The size and direction of the effect met the criteria fixed in advance, but the *P* value in epithelial cells did not reach 0.001, and the test was inconclusive. With the epithelial class restricted to the cell types named in the analysis plan, the difference was 1.02 (*P* = 6.0 × 10^−4^), and the criterion was met (Supplementary Note 1). The difference varied between tissues. In epithelial cells it was 3.66 in kidney and 1.27 in liver but −0.07 in lung. In lung it was 1.42 in T and NK cells, 0.50 in endothelial cells, −0.32 in fibroblasts and −0.56 in myeloid cells.

### The Ig-high malignant cell state in a lung cancer atlas tracks plasma-cell Ig load and is matched in T and NK cells

Sample-level values could hide a small malignant subset that makes its own Ig, the cell state reported in non-small cell lung cancer (18). This state was examined in single cells of LuCA (31). In 90 samples (29,426 malignant, 119,852 T and NK and 22,063 plasma cells), a median of 13.8% of malignant cells had Ig constant CPM of at least 1,000, and this fraction rose with the plasma-cell Ig load of the sample (Spearman ρ = 0.63, *P* = 4.4 × 10^−14^, Figure 4a). T and NK cells of the same sample reached the Ig-high state at a median rate of 24.0% (Figure 4b). Within quartiles of cell UMIs, the median log2 ratio of the malignant to the T and NK Ig-high rate was −0.05, and Ig-high malignant cells had a median *L* of 0.48.

**Figure 4.**
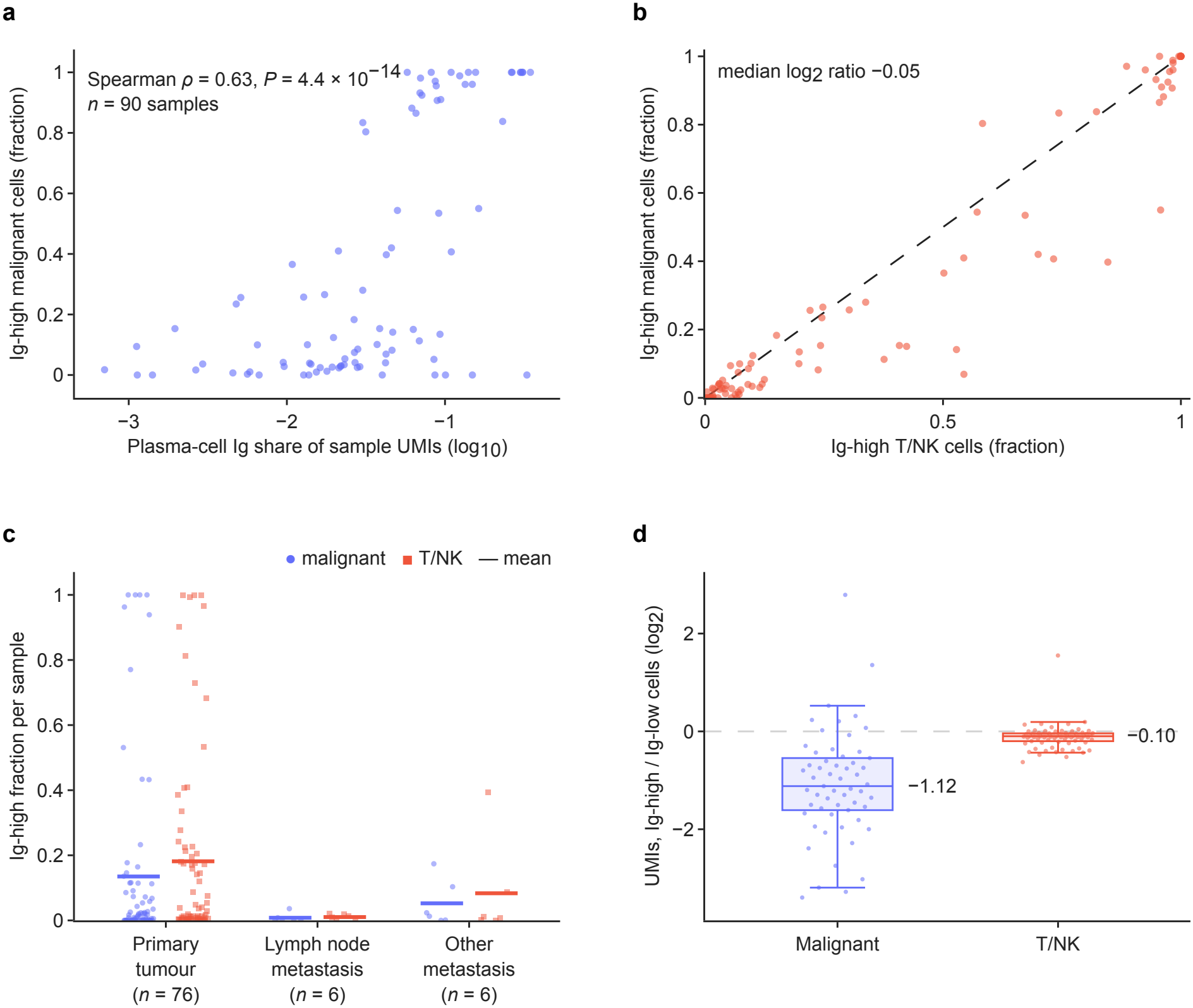
The Ig-high malignant cell state in the lung cancer atlas LuCA. In (**a**), (**b**) and (**d**), Ig-high cells have an Ig constant CPM of at least 1,000. In (**c**), they have a CPM of at least 1,000 for any one of IGHG4, IGHG1, IGHA1 or IGHG2. **a** Fraction of Ig-high malignant cells against the plasma-cell Ig share of the sample, one point per sample, with the Spearman correlation, its *P* value and the number of samples. **b** Ig-high fractions of malignant and T and NK cells of the same sample, one point per sample. The dashed line marks equal fractions, and the value given is the median log2 ratio of the two rates within quartiles of cell UMIs. **c** Ig-high fractions of malignant (circles) and T and NK (squares) cells of each sample by tumour site, with the mean as a horizontal bar and the number of samples below each site. Two samples annotated as normal tissue are not shown. **d** UMIs of Ig-high cells relative to Ig-low cells of the same sample, as a log2 ratio, in malignant and T and NK cells, with the median beside each box. The dashed line marks equal UMIs. Box plots and abbreviations as in Figure 2.

Thresholds of 300 and 3,000 CPM and the four-gene definition at all three thresholds gave the same result. Single genes met the criterion in eight of 15 combinations of gene and threshold and were inconclusive in seven, mostly at thresholds reached by few malignant cells (Supplementary Table S2). With the four-gene definition (IGHG4, IGHG1, IGHA1 or IGHG2 at 1,000 CPM), the CD274 difference reported for Ig-high malignant cells was present (log2 ratio 0.64 against Ig-low malignant cells of the same sample and UMI quartile), but Ig-high T and NK cells showed a similar difference (0.42).

With the four-gene definition, the Ig-high fraction differed between tumour sites in the same way in malignant and in T and NK cells (Figure 4c). Lymph node metastases (6 samples) had mean fractions of 0.008 and 0.010, against 0.135 and 0.182 in primary tumours (76 samples). Adjustment for plasma-cell Ig load and the T and NK Ig-high fraction changed the log odds ratio of lymph node metastases from −1.88 to 0.48, a 75% reduction in absolute value with reversed sign, which met the 50% reduction fixed in advance. For other metastases (6 samples), adjustment reduced the effect from −2.91 to −0.47 (84%). The lymph node estimate is imprecise. Of the 26 Ig-high malignant cells in the six metastases, 25 came from two Smart-seq2 samples and one from four 10x Genomics samples, and the interval of the adjusted log odds ratio was −2.22 to 1.74. Among the 52 samples from 10x Genomics libraries, adjustment changed the log odds ratio from −4.92 to −1.38 (72%), and neither interval had a finite lower bound, because resamples without any Ig-high cell in lymph node metastases were frequent (exploratory).

Doublets combine the transcripts of two cells (50–52). A plasma-tumour doublet would also give a plasma-cell marker ratio but would carry Ig at the scale of a plasma cell. Across the 71 samples with at least five Ig-high malignant cells, the median fraction of Ig-high malignant cells whose Ig reached 10% of the median Ig UMIs of a plasma cell of the same sample was 0.000, and no sample exceeded 0.1.

Cells with fewer endogenous UMIs reach a CPM threshold with less ambient Ig. Ig-high malignant cells had fewer UMIs than Ig-low malignant cells (median log2 ratio −1.12, 57 samples, Figure 4d), and Ig-high and Ig-low T and NK cells were similar (−0.10, 73 samples). UMIs per cell varied more among malignant cells than among T and NK cells of the same sample (median standard deviation of log2 UMIs 1.22 against 0.47, exploratory). The difference between the two medians was −1.02, and the median of the differences within samples was −0.94 (55 samples with both ratios). The depth ratio required at least five Ig-high and five Ig-low cells of the class. Both lay outside the margin of 0.5 fixed in advance, and this analysis was classified as mixed.

### Blood T and NK cells pooled with tumour cells carry tumour-level Ig

T and NK cells share the plasma-cell environment of their tumour in vivo, and their Ig could come from the tissue rather than from the droplet. Blood cells are separated from the plasma cells of the tumour tissue until the samples are pooled, and pooled designs test the suspension as the source directly. In the part of the cohort of Leader and colleagues (32) that was profiled by CITE-seq (53), suspensions were labelled with hashtag antibodies and pooled before encapsulation (54). In 11 droplet runs from two patients, tumour, non-involved lung and peripheral blood samples of the same patient were encapsulated together.

Blood T and NK cells carried the Ig level of tumour T and NK cells of the same run in every run (median log2 ratio 0.07, range −0.17 to 0.21, Figure 5a). The level differed between patients, from 2,521 to 3,675 CPM in the runs of one patient and from 19,167 to 30,565 CPM in the runs of the other. The repertoire of blood T and NK Ig matched the tissue plasma cells of the same run more closely than those of the other patient’s runs in all 11 runs, and both criteria fixed in advance for a pool shared within the run were met. The margin was small (cosine 0.97 to 0.99 with the own run and 0.95 to 0.98 with the closest run of the other patient). When the runs of all seven other patients were included, the own run ranked first in 8 of 11 runs (exploratory). With stricter rules for hashtags, cell classes and plasma cells, alone and combined, the own run ranked first among the runs of the two patients in all 11 runs, and the median log2 ratio was 0.05 to 0.09 (exploratory). Two features limit this test. The runs come from two patients, and the repertoire comparison therefore separates the patients rather than single runs. The blood samples of the patient with the higher Ig level also held 195 to 646 cells per run classified as plasma cells, against 0 to 4 in the other patient, and part of the shared Ig can come from blood. Cells classified as epithelial were assigned to blood in all 11 runs (Figure 5b), which indicates that some hashtag assignments are wrong.

**Figure 5.**
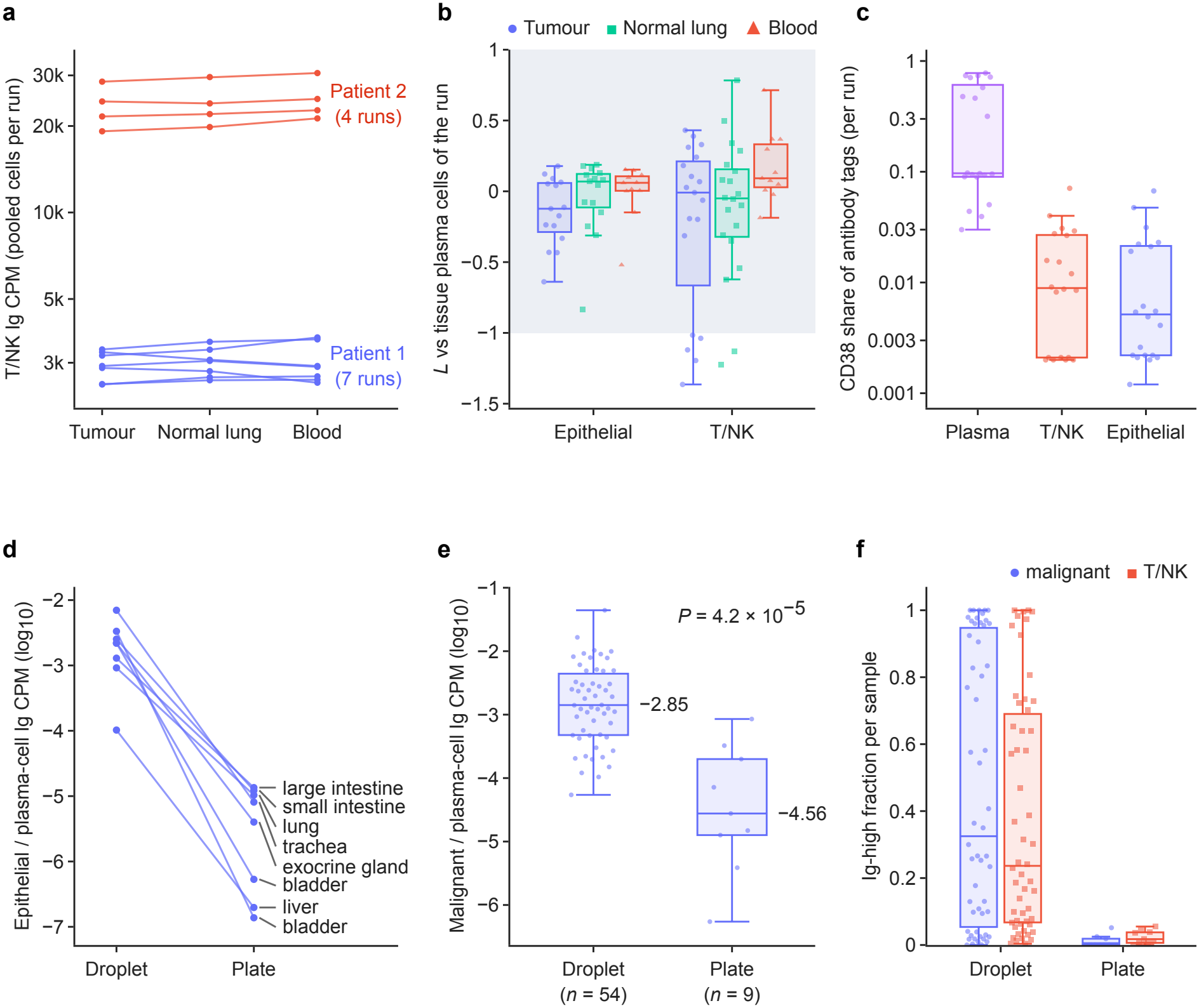
Ig in hashtag-pooled runs and in plate-based libraries. **a** Ig CPM of T and NK cells from tumour, non-involved lung and blood of one patient, encapsulated together in one droplet run of the CITE-seq cohort. Each line is one run, coloured by patient. **b** *L* of epithelial and T and NK cells against the tissue plasma cells of the run, by sample of origin, with circles for tumour, squares for normal lung and triangles for blood. The shaded band marks the ambient range of one log2 unit. **c** CD38 share of all antibody tags in plasma, T and NK and epithelial cells, one point per run. **d** Ratio of epithelial to plasma-cell Ig CPM in droplet and plate-based (Smart-seq2) libraries of the same donor and tissue in Tabula Sapiens. Each line is one donor-tissue pair, labelled by tissue. **e** Ratio of malignant to plasma-cell Ig CPM in droplet and plate units (one donor and tissue each) of LuCA, with the median beside each box, the number of units below and the two-sided Mann-Whitney *P* value. **f** Fractions of malignant (circles) and T and NK (squares) cells with Ig CPM of at least 1,000 in the units of (**e**) (exploratory). Box plots and abbreviations as in Figures 1 and 2.

The marker ratio extended the comparison to all 20 runs and 8 patients of the cohort. *L* against the tissue plasma cells of the run had a median of −0.12 in tumour epithelial cells, 0.07 in normal lung epithelial cells and between −0.05 and 0.09 in T and NK cells from tumour, lung and blood (Figure 5b). Empty droplets of the same runs, which contain only cell-free RNA, also carried the plasma-cell marker ratio (median *L* 0.07 over 20 runs, exploratory, Supplementary Note 1).

The antibody tags of the same cells, which carry their own ambient background (55), extended the doublet test and the PD-L1 link to protein. CD38 tags made up 3% to 78% of all antibody tags in plasma cells and 0.2% to 7.1% in T and NK cells (Figure 5c), and Ig-high T and NK and epithelial cells carried a median of 0.3% and 0.6% of the plasma-cell CD38 excess. The CD138 criterion could not be interpreted, because the CD138 tag share was lower in plasma cells than in T and NK cells in all 15 runs that included this tag. The CD27 excess was 0.19 in epithelial cells and −0.08 in T and NK cells (Supplementary Note 1). Epithelial cells with IGHG4 CPM of at least 1,000 had the IgG4 and PD-L1 tag shares of IGHG4-low epithelial cells (median log2 ratios 0.04 and 0.06, 25 sample units).

### Plate-based libraries without a shared suspension carry little Ig

In plate-based full-length libraries, each cell is sorted into its own well and lysed there (56,57), and cell-free RNA is expected to reach it only in the small volume sorted with it. Ambient RNA predicts less Ig relative to the plasma cells of the same sample in plate libraries, and intrinsic Ig predicts the same level on both platforms. Tabula Sapiens profiled the same tissues of the same donors with Smart-seq2 and droplet libraries (58). Eight donor-tissue pairs from four donors, four of them from one donor, had at least 10 plasma and 20 epithelial cells on both platforms (613 plasma and 2,420 epithelial cells in plate libraries, Supplementary Note 1). The ratio of epithelial to plasma-cell Ig CPM was lower in plate libraries in all eight pairs, by a median of 2.73 log_10_ units (range 1.95 to 4.38, Figure 5d). Transcripts of EPCAM, KRT8, KRT18 and KRT19 in the same epithelial cells differed by 0.07 to 0.58 log_10_ units between platforms in seven pairs and by 1.72 in the liver pair, whose plate library held mostly cholangiocytes and whose droplet library mostly hepatocytes. The Ig ratio of T and NK cells fell by 1.56 to 3.44 log_10_ units in five pairs and rose by 0.91 in one bladder pair with five such cells in the plate library. In the lung and trachea pairs, the plate libraries held two and one T and NK cells without Ig, and the ratio was undefined (exploratory).

LuCA (31) includes tumour samples profiled with Smart-seq2 (57). In nine plate units from eight patients (655 plasma and 1,751 malignant cells), each the cells of one donor and tissue, the ratio of malignant to plasma-cell Ig CPM had a median of 10^−4.56^, against 10^−2.85^ in 54 droplet units of 10x Genomics libraries (difference −1.71 log_10_ units, Mann-Whitney *P* = 4.2 × 10^−5^, Figure 5e). Malignant cells of plate units carried less Ig relative to plasma cells than T and NK cells of the same units (median difference −1.03 log_10_ units). The median fraction of Ig-high malignant cells was 0 in plate units and 0.33 in the droplet units of this comparison (Figure 5f, exploratory). In the 90 samples of the single-cell analysis, the median fraction was 0.67 in the 52 samples from 10x Genomics cohorts and 0.04 in the 38 samples from other cohorts. The matched pairs of Tabula Sapiens and the comparison in LuCA both met the criterion fixed in advance for a source that depends on the shared suspension.

### Tumour Ig in small cell lung cancer shares the repertoire of its library but not consistently the marker ratio

Ig-secreting malignant cells were reported in small cell lung cancer, with negligible Ig expression in fibroblasts and endothelial cells (17). If the Ig of these tumour cells is ambient, it should match the plasma cells of the same library, and tumour cells should resemble the other non-B cells of the library. The ten scRNA-seq libraries from three patients that underlie the claim were reanalysed from the aligned reads (Supplementary Table S3). Tumour Ig matched the plasma-cell repertoire of its own library better than that of other patients’ libraries in 6 of the 7 libraries with at least 20 tumour cells (86%). In these libraries, fibroblasts and endothelial cells carried 0.23 to 1.06 and 0.56 to 1.22 times the Ig per marker UMI of tumour cells.

Tumour *L* was −1.14, −0.30 and −2.38 in the three patients, within one log2 unit of the plasma cells in only one patient, and the analysis was inconclusive. No patient showed *L* above 2 in tumour cells or Ig-high tumour cells. Negative values arise when tumour cells express a marker gene themselves. In an exploratory analysis, DERL3 accounted for 41% to 94% of plasma-marker UMIs in tumour cells, against 1.0% to 9.0% in plasma cells, and 26% of tumour cells had DERL3 UMIs. Without DERL3, tumour *L* pooled by patient was 0.42, 1.41 and −0.77 (values of single libraries in Figure 6a).

**Figure 6.**
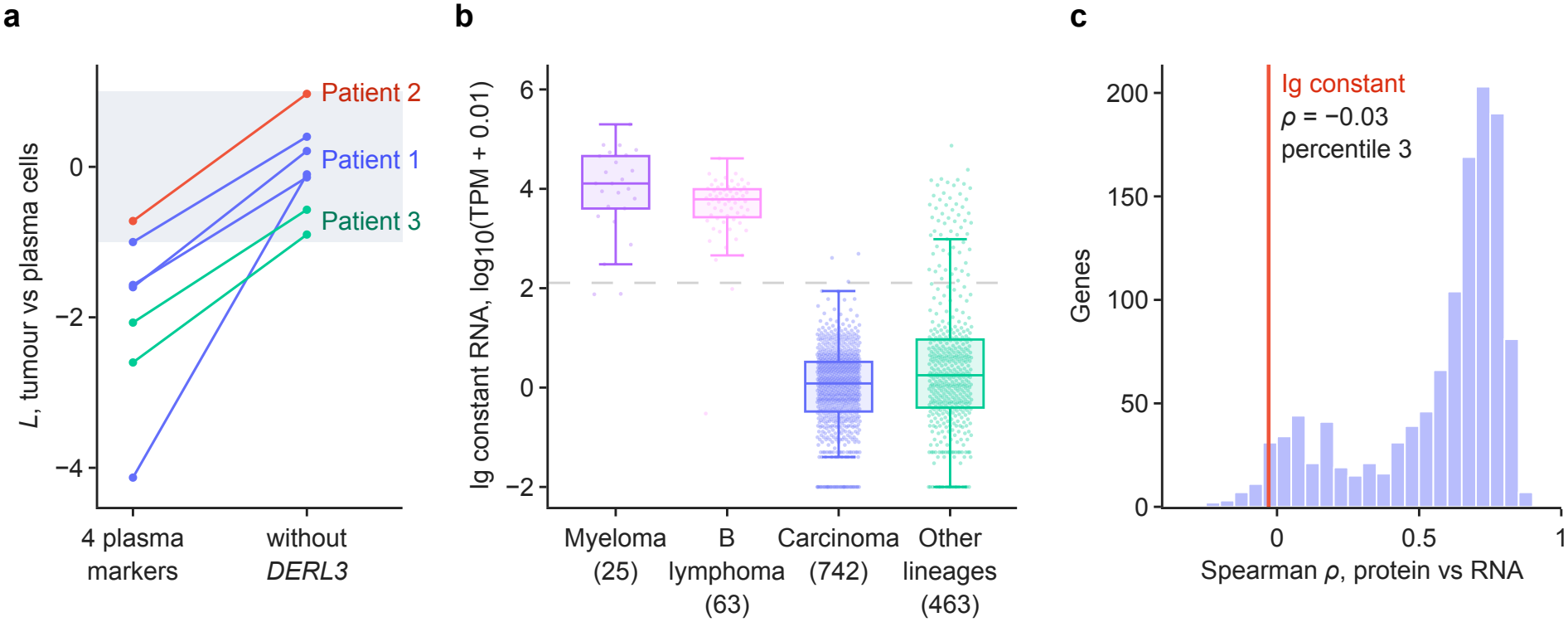
Small cell lung cancer libraries and cell lines. **a** *L* of tumour cells in the seven small cell lung cancer libraries with at least 20 tumour cells, computed with all four plasma-cell markers and without DERL3 (exploratory). Lines are libraries, coloured and labelled by patient, and the shaded band marks the ambient range of one log2 unit. **b** Ig constant-region RNA of all cell lines with RNA sequencing, by lineage, as log_10_(transcripts per million + 0.01). Numbers in parentheses are cell lines, and the dashed line marks 1% of the myeloma median. Box plots and abbreviations as in Figure 2. **c** Correlation of protein with RNA across carcinoma lines in the tandem mass tag proteomics dataset, for the 1,202 genes whose RNA varies across lines as much as Ig RNA. The red line marks the Ig constant-region value, given with its percentile among these genes.

### Carcinoma cell lines carry little Ig RNA, and their Ig protein does not follow it

Cultured cancer cell lines remove the plasma-cell source, and any Ig they carry must be their own. In RNA-seq of 742 carcinoma lines from Cell Model Passports (33–35), the median Ig constant-region expression was 1.20 TPM, against 12,808 TPM in 25 myeloma lines and 6,151 TPM in 63 B-cell lymphoma lines (Figure 6b). Of the carcinoma lines, 7.8% exceeded 10 TPM and 0.4% exceeded 100 TPM. The highest value, 493 TPM in the small cell lung cancer line DMS-79, was 26-fold below the myeloma median and came almost without variable-region transcripts (Supplementary Note 1). The five small cell lung cancer lines in which Ig protein was reported by immunoblot (DMS53, SW1271, NCI-H1339, NCI-H146 and NCI-H526) (17) had 0.32 to 4.03 TPM. A549 and NCI-H460, in which knockdown of IGHG4 reduced invasion (18), had 0.26 and 0.28 TPM (exploratory).

Low Ig RNA could still yield detectable protein. In data-independent acquisition proteomics of 949 lines (36), Ig constant-region protein was quantified in 258 of 540 carcinoma lines (47.8%) at a median of 4.4 log2 units below myeloma lines, and in tandem mass tag proteomics of 375 lines (37) the difference was 6.0 log2 units. Ig protein in carcinoma lines was not correlated with their Ig RNA (Spearman ρ = 0.052, *P* = 0.41, 257 lines, and ρ = −0.030, *P* = 0.63, 262 lines) or with the serum index, a measure of serum-protein carryover (ρ = 0.064 and −0.049). The protein difference was smaller than the 6.6 log2 units that would correspond to 1% of myeloma lines. Both datasets met the criterion fixed in advance for absence of intrinsic Ig through the RNA level and the lack of correlation.

RNA and protein of these lines were measured in separate experiments, and RNA explains only part of the variation of protein levels (59). In the tandem mass tag data, genes with similar variation of RNA across carcinoma lines had a median RNA-protein correlation of 0.665, and the Ig correlation lay at the 3rd percentile of these 1,202 genes (Figure 6c). In the data-independent acquisition set, the median correlation of matched genes was 0.150, and Ig lay at the 37th percentile, which did not meet the criterion of a rank below the 5th percentile (Supplementary Figure S4).

### Human tumour cells grown in mice carry almost no human Ig

Culture also removes the tumour microenvironment. Xenografts restore a tumour stroma, and because the tumour cells are human and the stromal plasma cells come from the mouse host, each Ig transcript is marked by its species. Ambient RNA predicts mouse Ig in human tumour cells. Ig made by the tumour cells predicts human Ig regardless of the host. Seven xenograft series of bladder, triple-negative breast, hepatocellular, anaplastic thyroid and colorectal cancer (38–44) gave 43 samples with 145,803 human cells. Of these samples, 20 came from nude mice, which have functional B cells, and 23 from NOD/SCID or NSG mice, which lack mature B cells (60–62).

Human tumour cells carried a median of 0.07 human Ig constant CPM, about 6,000-fold below the median of epithelial cells in the patient atlases (Figure 7a). Four hepatocellular carcinoma samples reached 12 to 47 CPM, a signal concentrated in a few Ig-dominated cells (Supplementary Note 1). In hosts without B cells, human tumour cells carried a median of 0.05 CPM of mouse Ig (at most 0.45 CPM), which bounds the assignment of Ig reads to the wrong species. The median in nude hosts was 0.20 CPM.

**Figure 7.**
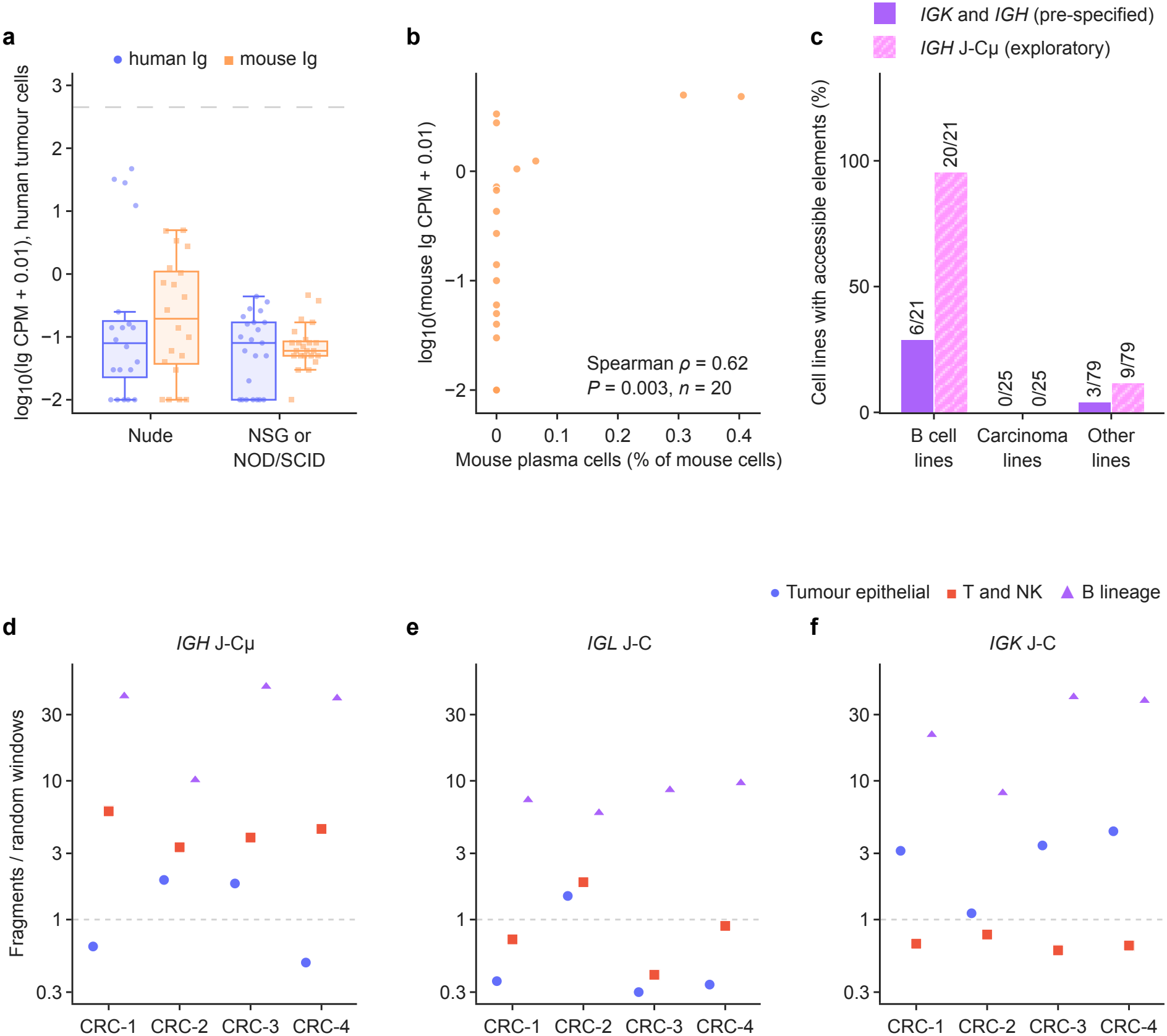
Xenografts and Ig locus chromatin. **a** Human (circles) and mouse (squares) Ig CPM in human tumour cells of xenografts, by host strain, one point per sample, as log_10_(CPM + 0.01). The dashed line marks the median epithelial Ig CPM of the patient atlases. NSG and NOD/SCID, immunodeficient mouse strains without B cells. Box plots and abbreviations as in Figure 2. **b** Mouse Ig CPM in human tumour cells, as log_10_(CPM + 0.01), against the fraction of mouse plasma cells, in samples from nude hosts (exploratory), with the Spearman correlation, its *P* value and the number of samples. **c** Percentage of cell lines with accessible Ig elements in DNase I hypersensitivity data of the Encyclopedia of DNA Elements, for the pre-specified rule that requires both the kappa (*IGK*) and heavy-chain (*IGH*) elements (solid bars) and for the heavy-chain element alone (hatched bars, exploratory). Accessible and tested lines are given above the bars. **d to f** Enrichment of scATAC-seq fragments over random genomic windows in the heavy-chain J-Cμ (**d**), lambda (*IGL*) J-C (**e**) and kappa J-C (**f**) elements, in tumour epithelial (circles), T and NK (squares) and B-lineage (triangles) cells of four colorectal cancers (CRC-1 to CRC-4). The dotted line marks the level of random windows.

Mouse plasma cells were rare, with at most three per sample, and no sample reached the 20 required for the test of host origin, which was inconclusive. In the four samples from nude hosts that contained mouse plasma cells, mouse Ig made up 81% to 100% of the Ig in human tumour cells. Across samples from nude hosts, mouse Ig in human tumour cells rose with the mouse plasma-cell fraction (Spearman ρ = 0.62, *P* = 3.4 × 10^−3^, 20 samples, exploratory, Figure 7b). In the 36 samples of the confirmation set, the median human Ig was also below 0.1 CPM, but the correlation was not significant (ρ = 0.31, *P* = 0.28, 14 samples).

### The heavy-chain Ig locus is closed in colorectal cancer cells

Chromatin gives a readout in patient tumours that ambient RNA does not reach. In Ig-producing cells, the J-C introns of the human heavy-chain and mouse kappa loci contain DNase I hypersensitive sites that are absent from other cell types (63,64). DNase I hypersensitivity and transposase accessibility map such elements across cell types (45,65). In DNase-seq data of ENCODE (45) covering 125 cell lines, two elements were examined: the kappa J-C element and the heavy-chain J-Cμ element, which contains the intronic enhancer Eμ (63). Both were accessible in none of 25 carcinoma lines, against a chance rate of 1.7%. The same rule identified only 6 of 21 B-cell lines, and the analysis was inconclusive. B cells that express lambda light chains have often deleted the kappa constant region (66,67), which may account for part of this low rate. The heavy-chain element alone, in an exploratory analysis, was accessible in 20 of 21 B-cell lines and in none of the 25 carcinoma lines (Figure 7c). Nine of 79 other lines also showed this element, among them T-cell leukaemia, myeloid and neuroblastoma lines and the prostate epithelial line RWPE2.

In tumours, the heavy-chain element was the primary readout. In scATAC-seq of four colorectal cancers (46), fragments in the heavy-chain J-Cμ element were enriched 10 to 48-fold over random windows in B-lineage cells, 3.3 to 6.0-fold in T and NK cells and 0.5 to 1.9-fold in tumour epithelial cells (Figure 7d). Epithelial enrichment lay 0.78 to 3.24 log2 units below that of T and NK cells and reached 1.2% to 19% of the B-lineage value, which met the criterion for a closed element in all four tumours (Supplementary Figure S5). The lambda J-C element was also below the T and NK level in tumour cells (−0.33 to −1.39 log2 units), but it reached 25% of the B-lineage value in one tumour, and this exploratory analysis was inconclusive (Figure 7e).

The kappa J-C element differed. Tumour epithelial cells showed 1.1 to 4.3-fold enrichment, above T and NK cells (0.60 to 0.78, from two to six fragments per tumour) and at 8.5% to 15% of the B-lineage value (Figure 7f), which met the criterion for an open element in three of four tumours (exploratory). Two colon samples without carcinoma showed similar epithelial enrichment (4.7 and 5.2), but T and NK cells were also enriched there (2.5 and 3.7), and the contrast was below the threshold for an open element (exploratory).

### Agreement of the tests with the predictions of ambient and intrinsic Ig

Figure 8 places 18 measures against the ranges fixed in advance. Of the 13 measures of atlases, pooled runs, plate libraries and small cell lung cancer libraries, 11 lay in the range predicted by ambient RNA. The difference between nucleus and cell suspensions was one of them, but its *P* value missed the threshold fixed in advance. The repertoire own-match in the atlases and the marker ratio in small cell lung cancer lay outside it without reaching the intrinsic range. The doublet test was mixed, and the CD138 protein test could not be interpreted (Table 1).

**Figure 8.**
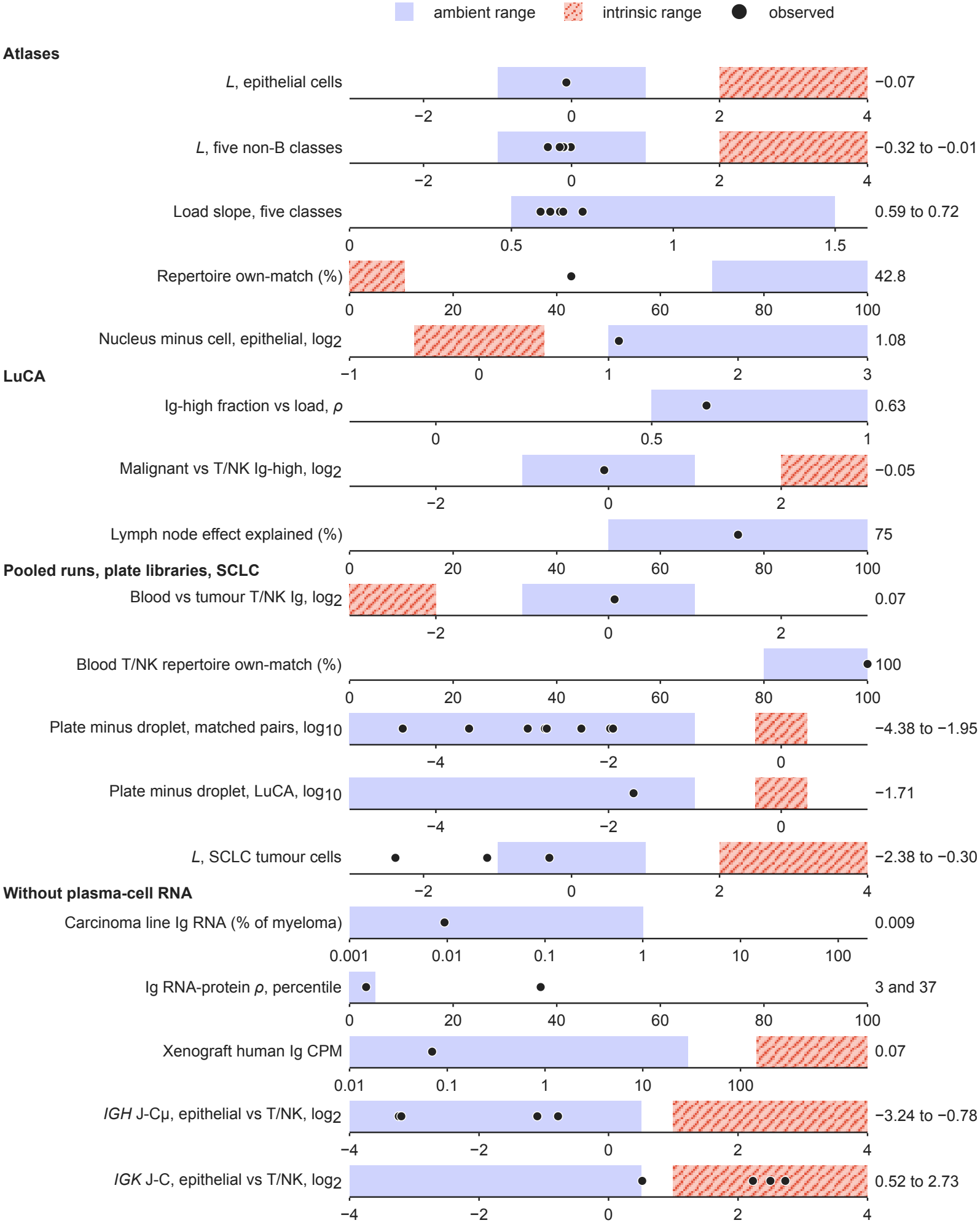
Selected measures against the two predictions. Each row is one measure. The blue band is the range predicted by ambient plasma-cell RNA, the red hatched band the range predicted by intrinsic Ig, or for the pooled runs by Ig specific to the sample of origin, where one was fixed in advance, and black points are the observed values. For small cell lung cancer, the intrinsic range was defined for Ig-high tumour cells, and the points show all tumour cells. Rows with several points show classes, patients, pairs, proteomics datasets or tumours, and the values at right are the observed value or range. Axes for carcinoma line Ig RNA and xenograft human Ig are logarithmic. *L*, plasma-marker ratio. ρ, Spearman correlation. CPM, counts per million UMIs. T and NK, T and natural killer cells. LuCA, lung cancer atlas. SCLC, small cell lung cancer. *IGH* and *IGK*, heavy-chain and kappa Ig loci. J-C, joining-constant element.

Five measures come from material without human plasma cells or from chromatin. Ig RNA of carcinoma lines, human Ig in xenografts and accessibility of the heavy-chain J-Cμ element in colorectal cancer lay in the range expected without intrinsic Ig. The RNA-protein correlation did so in the tandem mass tag data but not in the data-independent acquisition data. The kappa J-C element lay in the range predicted for intrinsic Ig in three of four tumours. The xenograft test as a whole, the two-element rule in cell lines and the lambda J-C element were inconclusive (Table 1).

## Discussion

Ig transcripts in malignant and other non-B cells behaved as RNA of the plasma cells of the same sample. They arrived with the plasma-cell programme at the plasma-cell ratio, scaled with the plasma-cell Ig load and almost disappeared in samples without plasma cells. They were also higher in nucleus preparations of kidney and liver, but not in lung epithelium, and this test was inconclusive. Blood T and NK cells carried tumour-level Ig when they shared a droplet run with tumour cells, and libraries in which each cell is lysed in its own well carried a median of 530-fold less Ig relative to plasma cells in matched pairs of Tabula Sapiens and 51-fold less in unpaired tumour samples. The load slopes of 0.59 to 0.72 lay within the range fixed in advance but below proportional scaling. T and NK cells, fibroblasts, endothelial and myeloid cells showed the marker-ratio and load patterns to a similar degree as epithelial cells. Without JCHAIN in the marker set, the ratio fell below the ambient range in four of the five classes. This is the direction opposite to intrinsic Ig, but it shows that the value of *L* depends on this marker.

The droplet tests alone cannot exclude intrinsic Ig below the ambient level, as the positive control moved *L* across the threshold for intrinsic Ig only between three and ten times the observed Ig level. Plate-based libraries reduce this background, and in them the epithelial Ig ratio fell to between 0.004% and 1.1% of the droplet value of the same donor and tissue, which bounds any intrinsic component in these non-tumour tissues. The tests without plasma cells close much of the remaining gap. Carcinoma lines expressed almost no Ig RNA, human carcinoma cells grown in mice carried almost no human Ig, and the heavy-chain locus, which every IgG, IgA and IgM molecule requires, was closed in colorectal cancer cells in vivo and, in an exploratory analysis, in carcinoma lines. The study does not show that no carcinoma cell makes Ig. An accessible kappa J-C element, Ig RNA above 10 TPM in 7.8% of carcinoma lines and Ig protein that did not follow Ig RNA in these lines remain as signals that plasma-cell RNA does not explain.

Several analyses did not meet the criteria fixed in advance. The comparison of nucleus and cell suspensions missed its *P* threshold, and the doublet test was mixed, because Ig-high malignant cells had fewer UMIs than the criterion allowed. The xenograft test lacked samples with enough mouse plasma cells, and the two-element chromatin rule failed its positive control in B-cell lines. The repertoire fingerprint matched the plasma cells of the same sample at eight times the chance rate, but at 42.8% rather than 70%, as polyclonal plasma cells share their most abundant constant and variable genes across individuals. In small cell lung cancer, DERL3 transcripts in tumour cells lowered *L* below the plasma-cell value, which points to endogenous DERL3 expression rather than to Ig without the plasma-cell programme. Without DERL3, *L* of one patient was 1.41, above the ambient range and below the intrinsic range. The RNA-protein correlation of Ig ranked below the 5th percentile of matched genes in one of two proteomics datasets. The kappa J-C element of colorectal epithelium was accessible at about a tenth of the B-cell level, in samples with and without carcinoma, without accessibility of the heavy-chain element, and a light chain alone does not form IgG or IgA.

The lung cancer studies also placed Ig-high malignant cells at the tumour periphery or invasive front by spatial transcriptomics (17–19). Two of them used a spot-based array (17,18) with spots of 55 µm in diameter, which can contain several cells (68), and a spot assigned to malignant cells can carry the Ig of a neighbouring plasma cell. The third used region-based and imaging-based assays (19), to which this argument does not apply directly. One study also stained IGHA1 in tumour sections and found it in areas without CD20 (17). CD20 is a marker of B cells that most plasma cells have lost (69), and its absence does not exclude plasma cells as the source. The cell lines in which Ig protein was detected (17) or IGHG4 was knocked down (18) had Ig RNA of at most 4.03 TPM in the present analysis, against a myeloma median of 12,808 TPM. The source of the protein and the effect of the knockdown in these lines remain to be explained. The reported link between Ig-high malignant cells and PD-L1 (18) was reproduced at the RNA level, but Ig-high T and NK cells showed a similar CD274 difference, and epithelial cells with high IGHG4 did not carry more PD-L1 protein in the CITE-seq cohort. Selection by Ig CPM also enriches for cells with less endogenous RNA, and any gene whose detection depends on cell RNA content will differ between Ig-high and Ig-low cells. Proposals of cancer-cell Ig as a therapeutic target (20) rest mainly on protein and functional data, which the present results do not address, but droplet single-cell data cannot serve as independent support for them without the controls used here.

The same mechanism affects the tools used to correct droplet data. Ambient-removal methods (23,24,26) remove this background only in part (25), and residual Ig could still define an Ig-high cluster. In pooled designs, which place samples labelled by hashtags or genotypes in one droplet run (54,70,71), the ambient pool is a property of the run rather than of the sample (71), and Ig profiles of pooled samples cannot be compared without accounting for the run.

The study has limitations. The lymph node comparison in LuCA met its criterion but rests on six metastases from two platforms, and its interval includes both a full and a negligible site effect. The test with pooled blood samples rests on two patients. In addition, most datasets were analysed with the author cell-type labels and pooled per sample, and a small subset of malignant cells with intrinsic Ig could be hidden within the pooled values, although the Ig-high rate and the marker ratio of single malignant cells in LuCA also met the ambient criteria. The CITE-seq panel lacked a functional CD138 antibody, and its IgG4 and PD-L1 tags measure surface protein. Cell lines and xenografts do not exclude Ig production that depends on human immune cells. Plate-based libraries covered eight non-tumour donor-tissue pairs from four donors and nine tumour units, and their read counts restrict the comparison to ratios within a sample. Single-cell chromatin data came from four colorectal cancers, and the small cell lung cancer reanalysis involved three patients. Finally, the controlled-access data of the original lymph node metastasis study were not analysed.

In conclusion, Ig transcripts in malignant and other non-B cells of droplet single-cell data carry the marker ratio and load dependence of the plasma cells in the same suspension, and at matched UMI depth Ig-high cells are as frequent among T and NK cells as among malignant cells. Without plasma-cell RNA, carcinoma cells carry little or no Ig RNA in culture and as xenografts, and their heavy-chain Ig locus is closed in colorectal cancer in vivo. Studies that assign Ig to cancer cells from droplet data should report the plasma-marker ratio with each marker left out in turn, the Ig-high rate of T and NK cells at matched UMI depth and the plasma-cell Ig load of the sample, and should confirm Ig production by methods that do not depend on droplet capture.

## Data availability

All input data are public. The atlas datasets and LuCA are available from CELLxGENE Census release 2025-11-08 (https://cellxgene.cziscience.com), with dataset identifiers in the code repository. Small cell lung cancer libraries are available from the NCBI Sequence Read Archive (PRJNA903556). The NCBI Gene Expression Omnibus holds the CITE-seq cohort (GSE154826), the xenograft series (GSE315628, GSE164715, GSE303201, GSE222791, GSE235216, GSE254890 and GSE314386) and the colorectal cancer scATAC-seq data (GSE201349). Cell line RNA-seq and ProCan-DepMapSanger proteomics are available from Cell Model Passports (https://cellmodelpassports.sanger.ac.uk), tandem mass tag proteomics from https://gygi.hms.harvard.edu/publications/ccle.html and DNase-seq peaks from the ENCODE portal (https://www.encodeproject.org). The analysis code, the decision criteria of every analysis, all result tables and the source data behind every figure are available at https://github.com/huulocmedvnu/cigg-audit under the MIT licence and are archived in Zenodo (version 1.2.2, https://doi.org/10.5281/zenodo.25400853) (72).

## Supplementary data

Supplementary Data are available with this preprint.

## Acknowledgements

The authors thank the investigators who made the single-cell, proteomic and chromatin data public. Claude Code (Anthropic) with the Claude Opus 5.5 model was used to write and run analysis code, to generate figures, and to draft and edit the text under the direction of the authors. The authors designed the study, checked the analyses and the text and take full responsibility for the content.

## Author contributions

T.H.L.T. conceived and designed the study, performed the analyses, interpreted the results and wrote the manuscript. V.T.L. interpreted the results from a clinical perspective and reviewed and edited the manuscript. C.K.N. searched the literature and data sources and reviewed and edited the manuscript. T.V.N. performed formal analyses and validated the software. All authors approved the final version and agree to be accountable for all aspects of the work.

## Funding

No specific funding was received for this work.

## Conflict of interest

None declared.

## Notes

https://doi.org/10.5281/zenodo.25400853

### Competing Interest Statement

The authors have declared no competing interest.

### Summary of Updates

The assignment of cell-type labels to cell classes was corrected, and all atlas and lung cancer atlas results were recomputed with unchanged decision criteria. The earlier assignment by partial names had placed some cell types in the wrong class. The atlas analysis now covers 58 atlases with 16.3 million cells (72 atlases with 20.8 million cells in version 2), and the epithelial plate-to-droplet difference is 530-fold in eight donor-tissue pairs. Immunoglobulin gene counts of Smart-seq2 plasma cells that had been truncated are used in full. The repertoire of blood T and NK cells is compared with the other patient with blood samples, as planned. Xenograft libraries deposited in two series are counted once (43 samples instead of 46). Organoid models are excluded from the cell-line RNA analysis (742 carcinoma lines instead of 812). Three carcinoma lines in the DNase-seq data are grouped with the carcinoma lines. Outcomes that changed: the comparison of nucleus and cell suspensions is now inconclusive, as is the single-gene definition with IGHG4 at 1,000 counts per million. The lymph node comparison, the repertoire of blood T and NK cells and the four-gene definition at 3,000 counts per million now meet their criteria. The correlation between mouse immunoglobulin in human tumour cells and mouse plasma cells is no longer significant in the confirmation set. The main conclusion is unchanged. Supplementary Note 1 compares the results of the versions. The abstract, all figures, Table 1, the Supplementary Data and several citations are updated.

