## Supplementary Data for "Ambient plasma cell transcripts as the source of immunoglobulin in cancer cells from droplet sequencing"

*Corresponding author: Thai Huu Loc Tran, tranthaihuuloc2@gmail.com, ORCID 0009-0009-1810-010X


Contents: Supplementary Figures S1 to S5, Supplementary Tables S2 and S3, Supplementary Note 1. Supplementary Table S1 (numbers of samples and cells of each atlas dataset by cell class, with assay and suspension type) is provided as a separate spreadsheet.

**Supplementary Figure S1.** How the measures of the atlases are computed. **a** Plasma-marker ratio $L$. UMIs are pooled over the cells of one class in one sample, and the ratio of Ig to plasma-marker UMIs of the class is compared with the same ratio in the plasma cells of the sample, as a log2 difference. Ambient Ig keeps the plasma-cell ratio ($L$ near 0), and intrinsic Ig raises it. The shaded intervals mark the ranges fixed in advance for ambient RNA (blue) and intrinsic Ig (red). **b** Plasma-cell Ig load, the share of all UMIs of a sample that are plasma-cell Ig. Epithelial Ig CPM is regressed on the load with one intercept per dataset (one line per dataset) and a slope common to all datasets. Ambient Ig predicts a slope near 1, and intrinsic Ig a slope near 0. **c** Repertoire rank. The square roots of the UMIs of all Ig constant and variable genes form the repertoire vector. The epithelial vector of a sample is compared by cosine similarity with the plasma cells of every sample of the dataset, and an own match is the own sample ranked first. With four samples compared, the chance of an own match is 1/4. **d** Positive control. Ig without plasma-marker transcripts is added in silico to the epithelial cells of every sample, in multiples of the median epithelial Ig CPM, and $L$ is recomputed. Points show the observed median $L$ at each multiple, and all other marks are schematic.

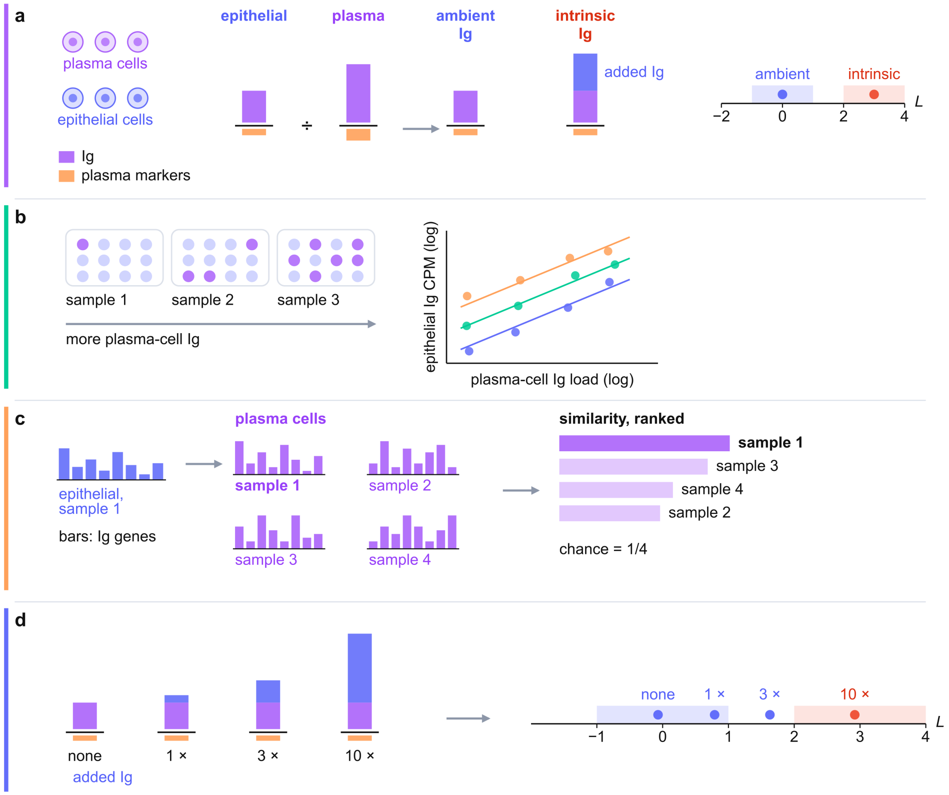

**Supplementary Figure S2.** How the single-cell and library-type measures are computed. **a** Ig-high rate at matched depth. Malignant and T and NK cells of one sample are divided at the quartiles of their UMIs, and cells with Ig CPM of at least 1,000 are counted as Ig-high. The log ratio of the Ig-high rates of the two classes is computed in each quartile and averaged, with weights given by the smaller class count. **b** Doublet measure. For each Ig-high malignant cell, its Ig UMIs are compared with 10% of the median Ig UMIs of a plasma cell of the same sample, and the measure is the fraction of Ig-high malignant cells above this line. Ambient Ig adds few UMIs and stays below this line, whereas a doublet with a plasma cell would exceed it. **c** Hashtag-pooled runs. Tumour, non-involved lung and blood of one patient are labelled with hashtag antibodies, pooled and encapsulated in one droplet run. Purple dots mark cell-free plasma-cell RNA shared by all droplets of the run, and the Ig CPM of blood T and NK cells is compared with that of tumour T and NK cells of the run. **d** Plate versus droplet libraries. For one donor and tissue profiled with both library types, the ratio of epithelial to plasma-cell Ig CPM is computed in each, and the difference is taken in $\log_{10}$ units. In droplet libraries, all cells of a run share one suspension. In plate libraries, each cell is sorted into its own well, away from the shared suspension. Ambient Ig predicts a lower ratio in plate libraries, and intrinsic Ig predicts equal ratios. Marks are schematic.

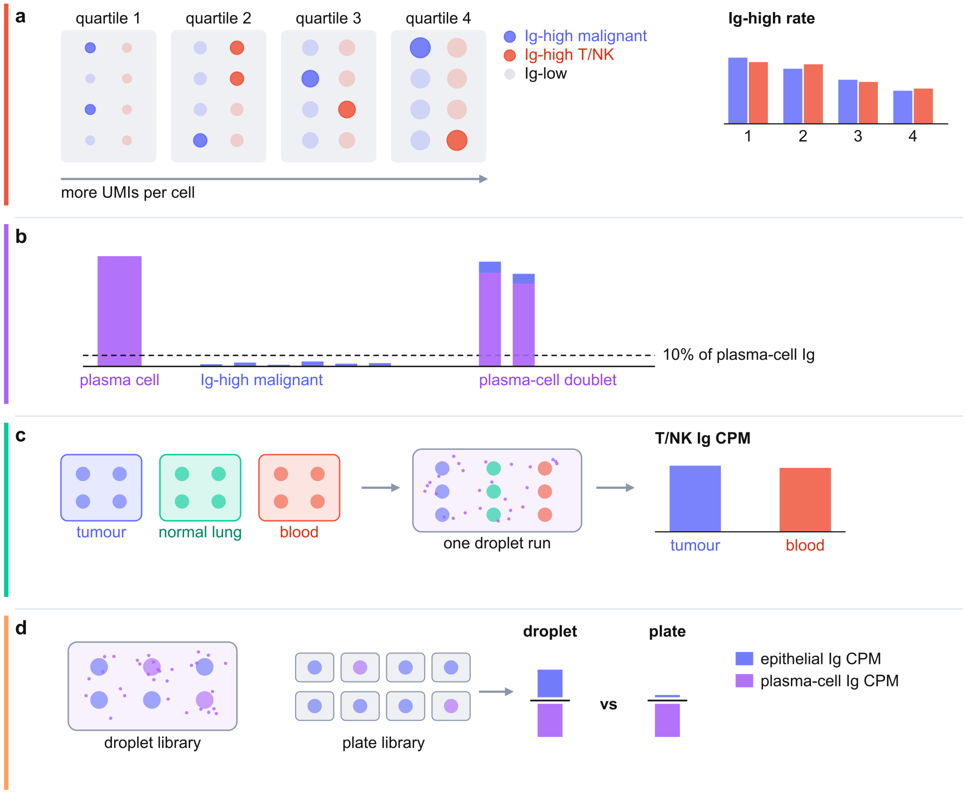

**Supplementary Figure S3.** Ig observed in non-B cells against the Ig expected from their plasma-marker transcripts. The expected value assumes that the class carries Ig and plasma-marker transcripts at the ratio found in the plasma cells of the same sample. Each point is one sample and class, coloured by class, with the number of samples per class above each panel. Points on the lowest row have no Ig UMIs. The solid line marks $L = 0$, where observed and expected Ig agree, the dotted lines mark $L = -1$ and 1, the ambient range, and the dashed line marks $L = 2$, the threshold for intrinsic Ig.

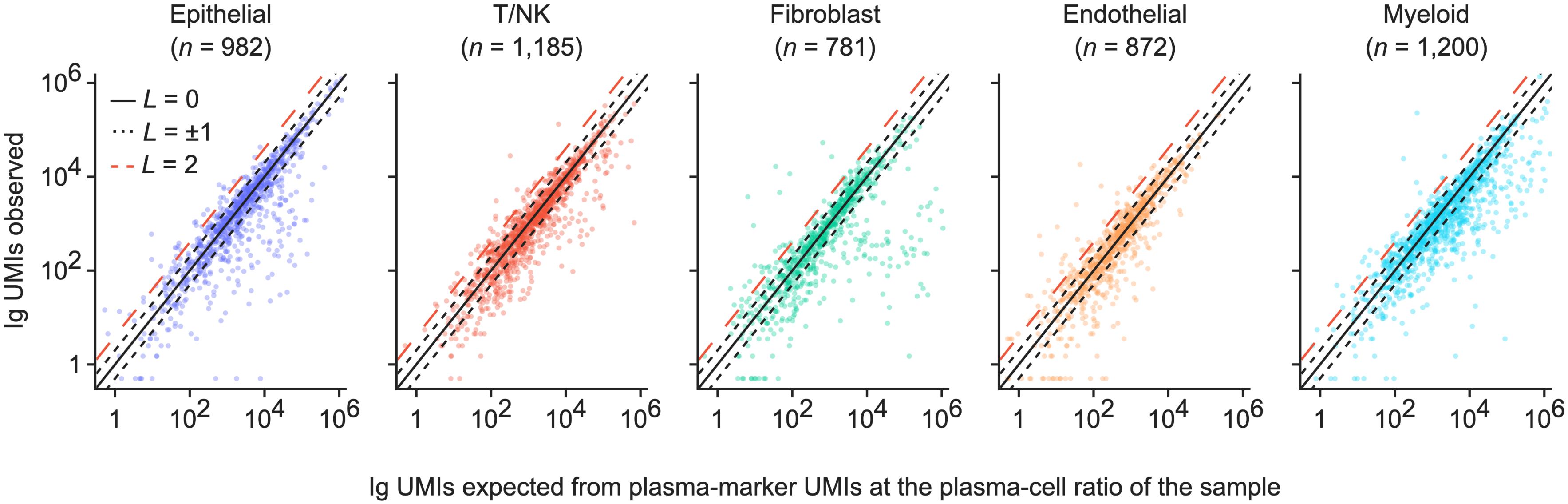

**Supplementary Figure S4.** Correlation of protein with RNA across carcinoma lines in the data-independent acquisition proteomics dataset. **a** All proteins quantified in at least 100 carcinoma lines. **b** Proteins whose RNA varies across lines as much as Ig RNA. The red line marks the Ig constant-region value, and $n$ is the number of genes.

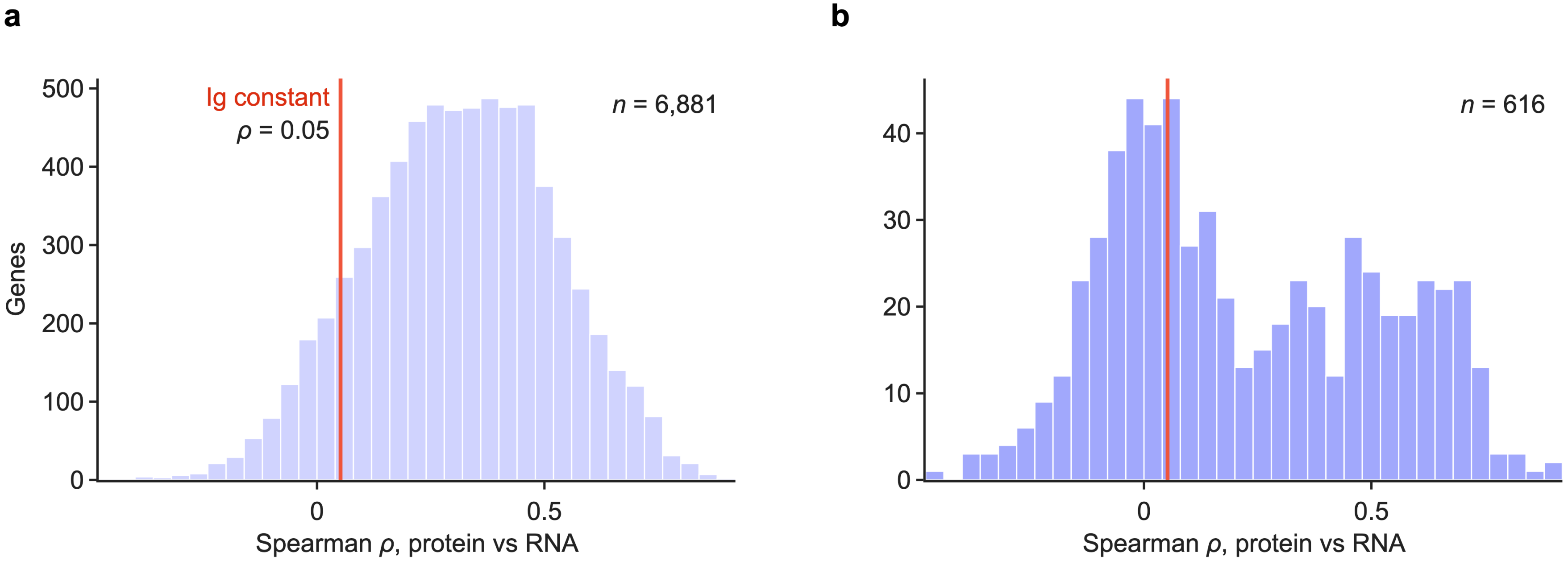

**Supplementary Figure S5.** Accessibility of the Ig joining-constant (J-C) elements in single-cell ATAC-seq of four colorectal cancers. Columns show the heavy-chain (*IGH*) J-Cμ (**a**), kappa (*IGK*) J-C (**b**) and lambda (*IGL*) J-C (**c**) regions, and rows show B-lineage, T and NK and tumour epithelial cells. Fragments are given per million fragments of each cell group, pooled over the four tumours, in 250 bp bins over each element and 20 kb on either side. The shaded interval marks the element, and the lowest track shows the Ig genes of the region.

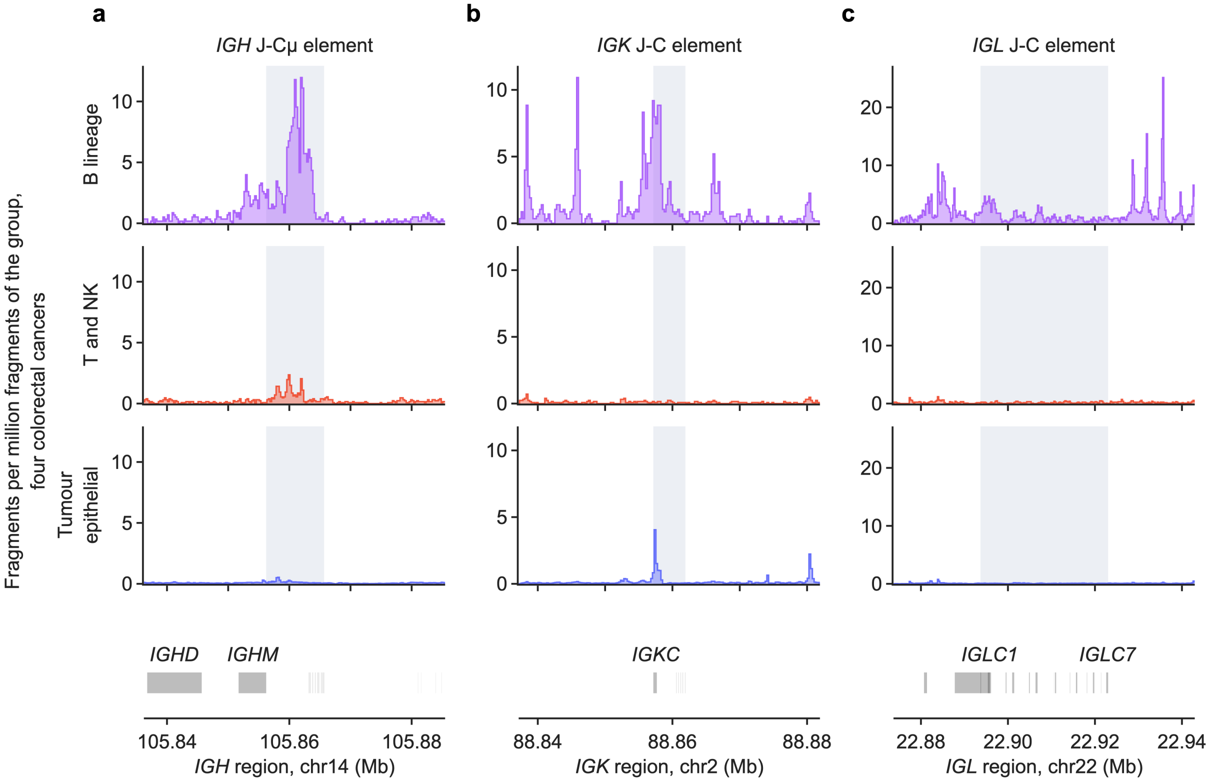

**Supplementary Table S2.** LuCA analyses with single Ig genes and the four-gene definition (IGHG4, IGHG1, IGHA1 or IGHG2). Ig-high cells have a CPM at or above the threshold for the sum of all Ig constant genes (primary definition) or for any listed gene. $\rho$, Spearman correlation of the Ig-high malignant fraction with the plasma-cell Ig load across 90 samples. Ratio, median log2 ratio of Ig-high rates in malignant and in T and NK cells within UMI quartiles. CD274, median log2 ratio of CD274 detection in Ig-high relative to Ig-low cells.

| Definition | Threshold (CPM) | $\rho$ | Ratio | Median $L$ | CD274, malignant | CD274, T and NK | Outcome |
| --- | --- | --- | --- | --- | --- | --- | --- |
| all Ig constant genes (primary) | 300 | 0.584 | −0.01 | 0.42 | not computed | not computed | ambient |
| all Ig constant genes (primary) | 1,000 | 0.627 | −0.05 | 0.48 | not computed | not computed | ambient |
| all Ig constant genes (primary) | 3,000 | 0.654 | −0.02 | 0.42 | not computed | not computed | ambient |
| four-gene definition | 300 | 0.645 | −0.24 | 0.28 | 0.17 | 0.27 | ambient |
| four-gene definition | 1,000 | 0.583 | 0.09 | 0.39 | 0.64 | 0.42 | ambient |
| four-gene definition | 3,000 | 0.515 | 0.63 | 0.65 | −0.27 | 0.57 | ambient |
| IGHG4 | 300 | 0.559 | 0.20 | 0.33 | −0.27 | 0.72 | ambient |
| IGHG4 | 1,000 | 0.462 | 0.74 | 0.83 | 0.75 | 0.78 | inconclusive |
| IGHG4 | 3,000 | 0.310 | 1.11 | 1.56 | −0.04 | 1.55 | inconclusive |
| IGHG1 | 300 | 0.608 | −0.16 | 0.34 | 0.58 | 0.71 | ambient |
| IGHG1 | 1,000 | 0.502 | 0.52 | 1.06 | 0.64 | 1.43 | inconclusive |
| IGHG1 | 3,000 | 0.307 | 0.92 | 1.19 | 1.20 | 1.81 | inconclusive |
| IGHA1 | 300 | 0.532 | −0.10 | 0.23 | 0.30 | 0.43 | ambient |
| IGHA1 | 1,000 | 0.509 | 0.24 | 0.34 | 0.67 | 0.69 | ambient |
| IGHA1 | 3,000 | 0.452 | 0.76 | 0.20 | −0.08 | 0.68 | inconclusive |
| IGHG2 | 300 | 0.542 | −0.10 | 0.75 | 2.55 | 1.48 | ambient |
| IGHG2 | 1,000 | 0.231 | 0.94 | −0.40 | 4.11 | 2.03 | inconclusive |
| IGHG2 | 3,000 | 0.226 | 1.16 | not estimable | not estimable | not estimable | inconclusive |
| IGKC | 300 | 0.553 | −0.03 | 0.47 | 0.31 | 0.40 | ambient |
| IGKC | 1,000 | 0.561 | −0.21 | 0.46 | 0.74 | 0.45 | ambient |
| IGKC | 3,000 | 0.613 | −0.01 | 0.39 | −0.38 | 0.30 | ambient |

**Supplementary Table S3.** Small cell lung cancer libraries. Cells per class, plasma-marker ratio $L$ of tumour cells and of Ig-high tumour cells against the plasma cells of the library, rank of the own-library plasma cells among plasma cells of the other patients for the tumour Ig repertoire, Ig per marker UMI of fibroblasts and endothelial cells relative to tumour cells, and $L$ of tumour cells without DERL3 (exploratory). Values were estimated in libraries with at least 20 tumour cells. Patient-level values in the main text pool tumour and plasma cells over the libraries of each patient and can lie outside the range of the per-library values.

| Library | Patient | Plasma | Tumour | Ig-high tumour | $L$ tumour | $L$ Ig-high | Own rank | Fibroblast | Endothelial | $L$ without DERL3 |
|---|---|---|---|---|---|---|---|---|---|---|
| P1_101 | 1 | 789 | 3809 | 1533 | −1.00 | −0.92 | 1 of 6 | 0.71 | 1.02 | 0.40 |
| P1_201 | 1 | 527 | 2685 | 738 | −1.57 | −1.33 | 1 of 6 | 1.06 | 0.84 | −0.14 |
| P1_203 | 1 | 379 | 2405 | 518 | −1.60 | −1.37 | 1 of 6 | 0.59 | 0.94 | 0.21 |
| P1_301 | 1 | 28 | 456 | 0 | −4.13 | not estimable | 1 of 6 | 0.23 | 1.22 | −0.10 |
| P1_401 | 1 | 78 | 3 | 0 | not estimable | not estimable | not estimable | not estimable | not estimable | not estimable |
| P2_201 | 2 | 705 | 100 | 8 | −0.72 | −2.19 | 1 of 9 | not estimable | not estimable | 0.97 |
| P2_401 | 2 | 163 | 1 | 0 | not estimable | not estimable | not estimable | not estimable | not estimable | not estimable |
| P3_201 | 3 | 126 | 108 | 54 | −2.60 | −2.64 | 2 of 8 | 0.36 | 0.56 | −0.90 |
| P3_203 | 3 | 66 | 65 | 46 | −2.07 | −2.05 | 1 of 8 | 0.32 | not estimable | −0.57 |
| P3_401 | 3 | 9 | 0 | 0 | not estimable | not estimable | not estimable | not estimable | not estimable | not estimable |

### Supplementary Note 1

$L$, plasma-marker ratio as log2 difference from the plasma cells of the same sample. UMI, unique molecular identifier. CPM, counts per million UMIs. TPM, transcripts per million. T and NK, T and natural killer cells. $D$, plate minus droplet ratio of class to plasma-cell Ig CPM in log10 units. ρ, Spearman correlation. LuCA, lung cancer atlas. CITE-seq, cellular indexing of transcriptomes and epitopes by sequencing. NSG, immunodeficient mouse strain without B cells. Own-match, the Ig repertoire is most similar to that of the plasma cells of the same sample or run.

**Tabula Sapiens pairs.** The eight donor-tissue pairs with at least 10 plasma and 20 epithelial cells on both platforms came from bladder (two donors), exocrine gland, large intestine, small intestine, liver, lung and trachea (labelled respiratory system in the atlas). Plate libraries held 613 plasma and 2,420 epithelial cells and droplet libraries 2,440 plasma and 31,621 epithelial cells. The plate library of the liver pair held 47 cholangiocytes and 4 hepatocytes, and the droplet library 72 cholangiocytes and 5,393 hepatocytes. Without the liver pair, the median $D$ was −2.74.

**CD138 tags in the CITE-seq cohort.** The antibody was present in 15 of the 20 runs, and its tag share was lower in plasma cells than in T and NK cells in all 15. The excess fixed in advance as the doublet criterion could be computed in two epithelial sample units only. Its median of 14.4 met the rule for doublets. Because the tag did not mark plasma cells in this cohort, this value does not measure plasma-cell protein and was not interpreted. CD38, a secondary tag that separated plasma cells from T and NK cells, showed no excess in Ig-high cells (median 0.006 of the plasma-cell excess in 15 epithelial units and 0.003 in 26 T and NK units). CD27, the other secondary tag, had a median excess of 0.19 in 12 epithelial units and −0.08 in 23 T and NK units. CD27 is also expressed by T cells and is not specific for plasma cells.

**Small cell lung cancer libraries.** Tumour $L$, pooled over the libraries of the first patient, did not depend on the Ig threshold that defined plasma cells (−1.01 to −1.18 for thresholds of 20 to 1,000 UMIs). DERL3 UMIs were found in 2,482 of the 9,628 tumour cells of the seven libraries with at least 20 tumour cells. Detection of ASCL1, the lineage factor of the dominant small cell lung cancer subtype [S1], did not differ between Ig-high and Ig-low tumour cells relative to the same contrast for CD3E in T and NK cells (median difference 0.02 log2).

**The cell line DMS-79.** In this small cell lung cancer line, the carcinoma line with the highest Ig RNA (493 TPM), IGHG4, IGHG1 and IGHM transcripts were accompanied by IGHJ transcripts but almost no variable-region transcripts (12.5 TPM). This pattern is consistent with transcription of the unrearranged heavy-chain locus. The only Ig protein quantified in the line was IGHD at low intensity (exploratory).

**Human Ig in hepatocellular carcinoma xenografts.** Four of six hepatocellular carcinoma samples carried 12 to 47 human Ig CPM after exclusion of graft-derived plasma cells, and 27 to 62 CPM with these cells included. Among all human cells of these samples, three to five cells whose UMIs were at least 10% Ig, mostly IGKC, held 88% to 99% of the human Ig, and the other human cells carried 0.2 to 7.3 CPM (exploratory). This profile fits plasma cells carried with the graft rather than tumour cells.

**Shared cell barcodes in xenograft libraries.** Six of the nine libraries of GSE314386 (GSM9395464 to GSM9395469) shared 18% to 51% of the cell barcodes of the smaller library in every pair, and all other pairs of the series shared less than 2%. In the two pairs examined, shared barcodes had fewer UMIs than the other barcodes and similar expression profiles in both libraries, which is consistent with reads exchanged between libraries sequenced together. Without this series, human tumour cells of the remaining 34 samples had a median human Ig below 0.2 CPM, and those from NSG hosts (14 samples) had at most 0.37 CPM of mouse Ig (exploratory).

**Repertoire own-match by disease.** The own-match rate of epithelial Ig was 40.9% in cancer samples (chance 4.1%) and 43.9% in samples without cancer (chance 6.1%).

**Empty droplets of the CITE-seq runs.** Against the plasma cells of the run, the empty droplets had a median $L$ of 0.07 (20 runs, range −1.27 to 0.74). Normal lung epithelial cells also had a median $L$ of 0.07 against the tissue plasma cells of the run (15 runs, range −0.84 to 0.19). Epithelial and T and NK Ig matched the ambient profile of the empty droplets of the same run (median $L$ −0.13 and −0.09 against the empty droplets, 20 runs, exploratory).

**Datasets without droplet libraries.** Three of the 58 atlas datasets contained no droplet library. Without them, the epithelial analysis had 852 samples with a median $L$ of −0.07 and an own-match rate of 41.5% (351 of 845 samples, chance 5.2%). In the two microwell datasets, median $L$ was −0.12 and own-match 25 of 31 samples (chance 6.5%). The CEL-seq2 dataset had four evaluable samples with a median $L$ of 1.15, too few for a conclusion about this method (exploratory).

**Assignment of labels to cell classes.** Table A compares the assignment of labels described in Materials and Methods with two alternatives. The first restricts epithelial cells to the types named in the analysis plan (epithelial, keratinocyte, hepatocyte, enterocyte, alveolar, basal, club, goblet, ductal, luminal and tubule cells) and the malignant cells of carcinomas. One outcome differed, the comparison of nucleus and cell suspensions, which met its criterion under this restriction.

The second is the assignment by partial names used in the first two preprint versions of this study. It placed plasmacytoid dendritic cells with plasma cells, mast cells, tuft cells, trophoblasts and myofibroblasts with T and NK cells, alveolar macrophages, alveolar fibroblasts, alveolar capillary endothelial cells, intraepithelial T cells and the malignant cells of lymphoma, glioma and melanoma with epithelial cells, and club cells with B cells. Fourteen of its 74 eligible datasets do not hold 50 plasma cells and 500 epithelial cells under the present assignment.

The first two preprint versions also differed in the following respects. Counts of single Ig genes in Smart-seq2 plasma cells of LuCA were truncated at 65,535 reads in the analyses of gene definitions, sites and doublets. Blood T and NK repertoires were compared with the runs of all other patients instead of the planned comparison with the other patient with blood samples. The carcinoma lines included 70 organoid models (812 models with a median of 1.00 TPM, against 742 lines with 1.20 TPM), the xenografts included libraries deposited twice (46 against 43 samples), and three carcinoma lines in the DNase-seq data were counted as other lines. In the positive control, the added variable-region UMIs also entered the load slope. The first version included the two datasets without Ig counts.

Four outcomes in Table 1 differ from the second preprint version. The lymph node comparison (46% to 75%), the repertoire of blood T and NK cells (8 of 11 to 11 of 11 runs) and the four-gene definition at 3,000 CPM now meet their criteria, and the comparison of nucleus and cell suspensions no longer does. Among the single-gene definitions of Ig-high cells in LuCA, *IGHG4* at 1,000 CPM changed from met to inconclusive (Supplementary Table S2). The criteria are unchanged. The preprint results were known when the present assignment was defined and the other differences were corrected.

**Table A.** Results under three assignments of labels to classes. The blood T and NK row does not depend on cell-type labels, and its values differ because of the comparison set. The lymph node row also reflects the truncated counts described above. The LuCA rows use only cells labelled malignant in the epithelial class and are identical under the two later assignments.

| Measure | Partial names (preprint version 2) | Epithelial types of the plan | Present assignment |
| --- | --- | --- | --- |
| Datasets with Ig counts, samples | 72, 5,259 | 58, 4,230 | 58, 4,230 |
| Evaluable epithelial samples | 1,069 | 833 | 887 |
| Median epithelial $L$ | 0.03 | −0.06 | −0.07 |
| Range of median $L$, five classes | −0.19 to 0.12 | −0.32 to −0.01 | −0.32 to −0.01 |
| Range of load slopes, five classes | 0.58 to 0.64 | 0.59 to 0.70 | 0.59 to 0.72 |
| Own-match (chance) | 40.8% (5.8%) | 43.5% (5.7%) | 42.8% (5.3%) |
| Nucleus minus cell, epithelial, log2 | 1.47, met | 1.02 ($P = 6.0 \times 10^{-4}$), met | 1.08 ($P = 4.4 \times 10^{-3}$), inconclusive |
| LuCA samples | 101 | 90 | 90 |
| Ig-high fraction and load in LuCA, $\rho$ | 0.68 | 0.63 | 0.63 |
| Malignant to T and NK Ig-high ratio, log2 | −0.12 | −0.05 | −0.05 |

| Measure | Partial names (preprint version 2) | Epithelial types of the plan | Present assignment |
| --- | --- | --- | --- |
| Lymph node effect, reduction | 46%, not met | 75%, met | 75%, met |
| Doublet test, difference of depth ratios | −1.05 | −1.02 | −1.02 |
| Plate minus droplet, matched pairs, $\log_{10}$ | −2.30 (5 pairs) | not computed | −2.73 (8 pairs) |
| Plate minus droplet, LuCA, $\log_{10}$ | −1.74 | −1.71 | −1.71 |
| Blood T and NK own-match | 8 of 11 runs, not met | 11 of 11 runs, met | 11 of 11 runs, met |
